# Contraction and Methylation of G4C2 Nucleotide Repeat Expansion by dCas9-Dnmt3a Alleviate the Pathology of C9orf72-associated ALS and FTD

**DOI:** 10.64898/2026.12.11.773356

**Authors:** Ji Hyun Hwang, Rachel Gonzalez, Shiwei Cao, Junming Qian, Richard Pan, Isabel MacFarland, Lisa E.L. Romano, Sarah Lind, Julian Halmai, Mireia Carcolé, Neil Shneider, Adrian M. Isaacs, Laura P. W. Ranum, Kyle Fink, X. Shawn Liu

## Abstract

Nucleotide repeat expansion mutations have emerged as a new category of genetic cause for neurological diseases, so approaches to selectively modify expanded repeats within their genomic context are needed. Focusing on the GGGGCC (G4C2) repeat expansion in *C9orf72* locus, the most common genetic cause for ALS and FTD (C9-ALS/FTD), we report that CRISPR/dCas9-Dnmt3a can contract and methylate the G4C2 repeat expansion. Using patient-derived iPSC and motor neurons, we find that targeting G4C2 repeats by dCas9-Dnmt3a results in the contraction of hundreds of pathological G4C2 repeats without detectable off-target effects at the transcriptional level. Mechanistically, G4C2 repeat contraction can be induced by dCas9 alone in an editor expression-dependent manner; the contracted repeats are stable without dCas9; and inhibition of MutSβ or knockdown of its core component MSH2 in DNA mismatch repair pathway attenuates repeat contraction. Phenotypically, two hallmarks of C9-ALS/FTD, RNA foci and dipeptide repeat proteins (DPRs), are significantly reduced after dCas9-Dnmt3a editing, and the electrophysiological defects of the edited C9 motor neurons are rescued. Extending these findings in vivo, we demonstrate the rescue of RNA foci and DPR phenotypes in C9 mouse model by dCas9-Dnmt3a-mediated editing. Together, our findings reveal a surprising capacity of dCas9-Dnmt3a to remodel pathogenic G4C2 repeat expansions in situ, paving the way to develop new therapeutic strategy for nucleotide repeat diseases.

**Highlights:**

- dCas9-Dnmt3a induces G4C2 repeat contraction and methylation in C9-ALS cells and mice.
- Inactivation of MutSβ in DNA mismatch repair attenuates G4C2 repeat contraction.
- RNA foci, DPR, and electrophysiological defects are alleviated in edited C9-ALS motor neurons.
- Methylation editing *in vivo* rescues molecular defects in C9 mouse model.

## Introduction

Short tandem nucleotide repeats, stretches of 2 – 12 bp-long repeating tracts of DNA, represent 3% of the human genome and are interspersed throughout the genome^1^. Such repeats are intrinsically unstable ^2,3^, and expansions of these simple sequence repeats have been linked to more than 70 human disorders primarily affecting the nervous system^4,5^. For instance, the expanded hexanucleotide repeat of GGGGCC (G4C2) in the *C9orf72* locus is the most common genetic mutation causally linked to both the neurodegenerative motor disease amyotrophic lateral sclerosis (ALS) and to frontotemporal dementia (FTD), characterized by degeneration of the frontal and temporal lobes of the brain. Documented cellular defects associated with the G4C2 repeat expansion include loss-of-function through haploinsufficiency, RNA foci formed through bidirectional transcription of the expanded region, which can adopt secondary structure and sequester RNA binding proteins, and the accumulation of toxic dipeptide repeat proteins (DPRs), products of the expanded *C9orf72* transcripts created through repeat associated non-AUG mediated (RAN translation)^6^. These molecular defects originating from the repeats contribute to the degeneration of motor neurons in ALS and/or the degeneration of frontotemporal cortical neurons in FTD. Thus, new approaches are needed to selectively modify these pathological nucleotide repeat expansions.

Interestingly, not all G4C2 expansion carriers develop ALS or FTD with the same trajectory^7^. While some manifest either or both by the age of 58 years, a significant portion of mutant carriers (∼50%) are asymptomatic at the same age ^7–9^ suggesting that other factors modify the onset and phenotype of this disease. Twin studies estimated that epigenetic factors contribute to the risk of developing ALS^10^. Unlike other well-characterized trinucleotide expansion disorders^5^, the correlation between G4C2 repeat length and disease severity is unclear^11,12^. There are potentially both technical and biological explanations: the sheer length and pure-GC rich content make accurate length definition difficult, while epigenetic modifications around the *C9orf72* locus have been shown to modulate disease expression.

DNA methylation in the context of CpG dinucleotides is a critical epigenetic mechanism that enables our genome to integrate extrinsic signals including developmental cues and environmental factors by orchestrating the transcriptional network^13^. Dysregulation of DNA methylation plays important roles during the pathogenesis of human diseases ^13,14^. Interestingly, hypermethylation of the G4C2 repeats was reported in 97% of G4C2 expansion carrier samples using conventional PCR-based approaches ^15^. Hypermethylation of the CpG island-1 (CGI-1) upstream of G4C2 in the *C9orf72* promoter region was observed in 41% of *C9orf72* mutant carriers and correlated with increased length of the G4C2 repeats ^16^; the CpG island-2 (CGI-2) downstream of G4C2 has been understudied. The methylation status of G4C2 and CGI-1 is linked to the formation of RNA foci and the production of toxic DPRs in patients with C9-ALS/FTD^17^. However, the question of how methylation status influences the manifestation of the disease phenotype remains elusive, because hypermethylation of G4C2 and CGI-1 has been correlated with both amelioration of disease phenotypes ^17–21^ and accelerated disease progression ^16^.

As such, we used both patient-derived induced pluripotent stem cells (iPSCs) and mouse model to interrogate the function of DNA methylation at the *C9orf72* locus. The use of iPSCs derived from C9-ALS/FTD patients is a powerful approach as these lines can be differentiated into disease-relevant cell types such as motor neurons (MNs), and G4C2 repeat expansions within *C9orf72* can be studied in their native genetic and molecular contexts^22,23^. Valuable work by others have extensively demonstrated that patient-derived iPSC lines and their isogenic controls are robust disease models, as they recapitulate key pathological features and MN dysfunction ^24–29^. Besides C9 iPSC, a few mouse models carrying the human *C9orf72* gene with G4C2 repeats were generated and reported to recapitulate key molecular defects including RNA foci and DPRs as the hallmark for C9-ALS^30–32^.

To dissect the functional significance of these DNA methylation events for the pathogenesis of C9-ALS/FTD, we applied our DNA methylation editing tool, which consists of a catalytically dead Cas9 (dCas9) fused with the catalytical domain of a de novo DNA methyltransferase Dnmt3a^33^. Our tool dCas9-Dnmt3a and target sgRNA were lentivirally introduced to C9-ALS iPSC to edit the G4C2 repeat in these cells and derived MNs. We were surprised to find that targeting G4C2 repeats by dCas9-Dnmt3a led to the contraction and methylation of repeats, resulting in phenotypic rescue of edited MNs. Interestingly, repeat contraction can be induced by dCas9 alone and stably maintained without the editor. When we performed *in vivo* methylation editing by using transgenic mice expressing a bacterial artificial chromosome (BAC) carrying a copy of the human *C9orf72* gene with about 500 G4C2 repeats^34^ and a Cre-dependent dCas9-Dnmt3a cassette^35^, we found C9-ALS associated molecular defects were rescued by dCas9-Dnmt3a-mediated editing. As the G4C2 expansion serves as the monogenetic driver of pathology in C9-ALS/FTD, contracting this repeat region and reversing the phenotypic consequences of its presence, as we observe in the present editing study, effectively addresses its root cause. Our findings establish dCas9-Dnmt3a editing as a strategy to remodel pathogenic nucleotide repeat expansions.

## Results

### Targeted DNA methylation of G4C2 repeats reduced RNA foci in C9-ALS iPSC

To investigate the function of DNA methylation at the *C9orf72* (C9) locus for C9-ALS/FTD, we first examined the methylation status of G4C2 hexanucleotide repeat expansion (HRE) and two flanking CpG islands (CGI-1 and CGI-2) regions as illustrated in **Fig 1A**. We used an iPSC line isolated from an ALS patient (C9-ALS iPSC) carrying about 800-1000 G4C2 repeats, an isogenic control iPSC line in which these G4C2 repeats were deleted by CRISPR/Cas9 strategy ^36^, and a healthy hESC line (WIBR-3) with wild-type *C9orf72* without G4C2 expansion mutation as another control^37^. As shown in **Fig 1B**, the CGI-1 upstream of G4C2 repeats is hypermethylated compared to the isogenic and hESC controls, which is consistent with previous observation showing high methylation level of CGI-1 associated with G4C2 repeat expansion ^16,17,19,21^, whereas CGI-2 downstream of G4C2 repeats is hypomethylated in this C9-ALS iPSC line. To overcome the technical challenges in measuring the methylation status of long G4C2 repeats, we applied PacBio long-read whole-genome sequencing (WGS) to examine the methylation level of G4C2 across the entire repeat region. As shown in **Fig 1C**, the two G4C2 repeats on the wild-type allele and most of G4C2 repeats on the mutant allele are unmethylated, which is consistent with previous report using Nanopore-based long read sequencing of C9-ALS/FTD patient-derived iPSC line^38^. Importantly, we confirmed this hypomethylation status of the majority of G4C2 repeats by analyzing a recently released Target ALS long-read sequencing database including postmortem brain samples from C9-ALS patients (Supplementary **Fig S1**), validating that the interrogated C9-ALS iPSC line recaptures this patient-specific DNA methylation signature.

**Figure 1.**
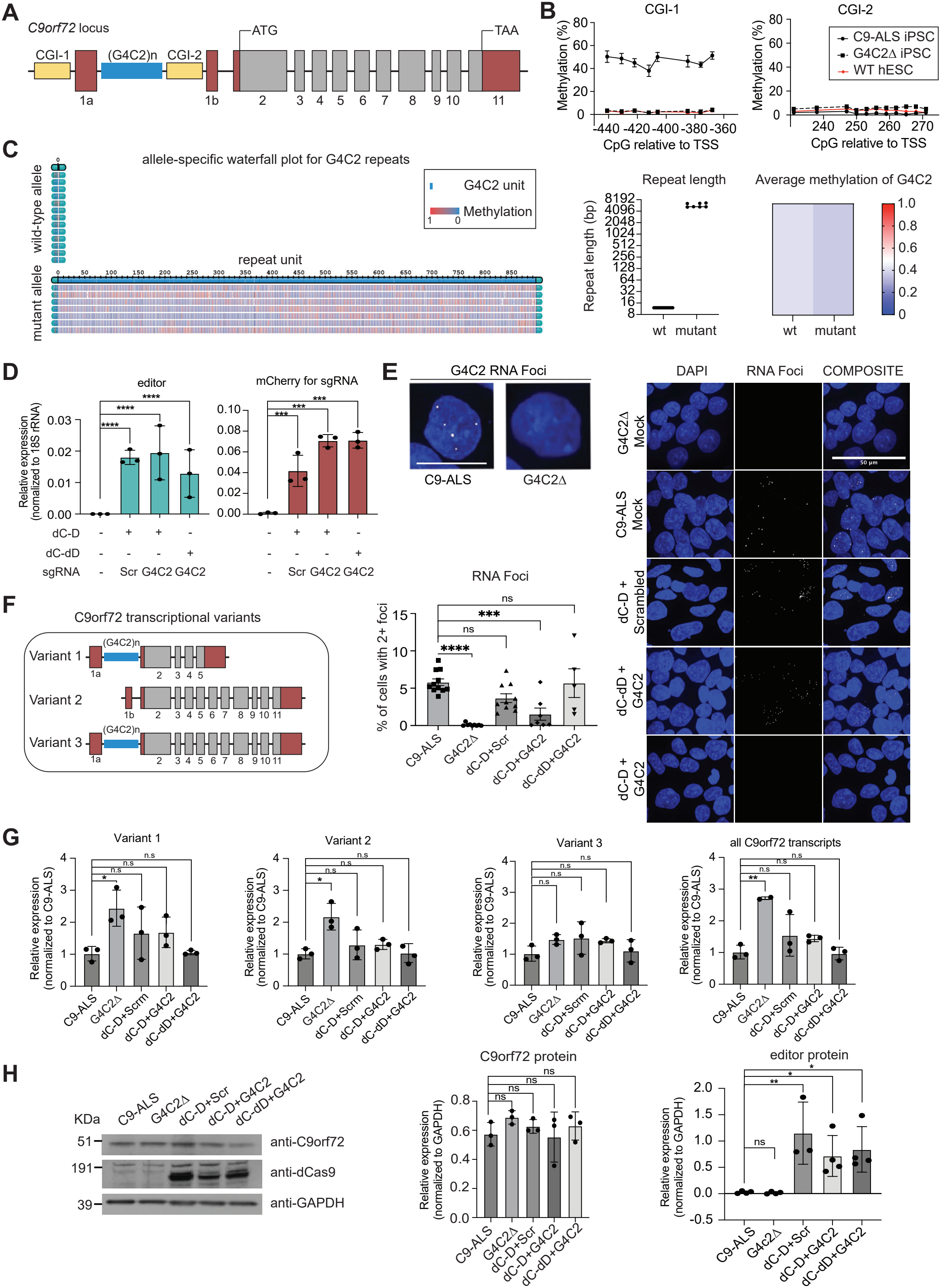
Methylation editing of C9-ALS iPSC. A. Schematic illustration of the *C9orf72* gene locus. B. Pyrosequencing of CGI-1 and CGI-2 using C9-ALS iPSC, its isogeneic control (G4C2Δ), and a wild type hESC (N=3). C. Long-read sequencing of G4C2 repeats on the wild-type and mutant alleles of *C9orf72* in C9-ALS iPSCs. Left panel: waterfall plot showing G4C2 repeat number and CpG methylation level, with each horizontal bar representing the repeat-spanning portion of an individual read (13 reads for the wild-type allele and 7 reads for the mutant allele). Middle panel: repeat length in base pairs for each allele, with each dot representing a read. Right panel: average CpG methylation of the repeats for each allele. D. qPCR analysis of editor expression and mCherry expression for sgRNA in mock C9-ALS iPSC, edited by dCas9-Dnmt3a (dC-D), or by dCas9 fused with a catalytically dead Dnmt3a (dC-dD), with a G4C2 target sgRNA or a non-targeting control scrambled sgRNA labeled as Scr (N=3; shown is the mean of relative expression ± SD of biological replicates. *** P<0.001, **** P<0.0001, One-way ANOVA with Dunnett’s post-hoc analysis). E. RNA FISH for sense G4C2 RNA foci in the cells in D and quantification of the percentage of cells with 2 or more foci (scale bar = 50 μm; shown is the mean percentage ± SEM of biological replicates; N=5-11; *** P < 0.001, **** P<0.0001, One-way ANOVA with Dunnett’s post-hoc analysis). F. Schematic illustration of three C9orf72 transcriptional variants. G. qPCR analysis of C9orf72 transcriptional variant 1, 2, 3, or the total transcripts using variant-specific primers in these cells (N=3; shown is the mean relative expression ± SD of biological replicates. *P<0.05, **P<0.01, One-way ANOVA with Dunnett’s post-hoc analysis). H. Western blot analysis of protein levels of C9orf72, dCas9-Dnmt3a, dCas9-dead Dnmt3a, and GAPDH (N=3-4; shown is the mean of relative expression ± SD of biological replicates. * P<0.05, ** P<0.01, One-way ANOVA with Dunnett’s post-hoc analysis).

Thus, we took advantage of the presence of NGG within the G4C2 repeats as a PAM sequence for CRISPR system and designed a G4C2-repeat targeting sgRNA (CGGGGCCGGGGCCGGGGCCG) to guide a DNA methylation editor dCas9-Dnmt3a (dC-D) to methylate the CpG sites within the G4C2 repeats. We included a dCas9 fused with a catalytically dead Dnmt3a enzymatic domain (dC-dD) as well as a scrambled (Scr) sgRNA lacking target in the human genome as two control groups. We delivered the editors (dC-D or dC-dD) with a GFP fluorescent mark and sgRNAs (G4C2 target sgRNA or Scr control sgRNA) with an mCherry fluorescent mark via lentiviral transduction of C9-ALS iPSC and confirmed the expression of dCas9-Dnmt3a and sgRNA by qPCR shown in **Fig 1D**.

Next, we assayed for the presence of RNA foci in the methylation edited C9-ALS iPSC, one of the hallmark molecular defects associated with C9-ALS, using RNA FISH. As shown in the upper left panel of **Fig 1E**, RNA foci were successfully detected in the C9-ALS iPSC, but not in the isogenic control (G4C2Δ) lacking G4C2 repeats. As shown in the right panel and quantified in the lower left panel of **Fig 1E**, the percentage of cells with RNA foci was significantly reduced in C9-ALS iPSC edited by dCas9-Dnmt3a with G4C2-targeting sgRNA (dC-D + G4C2 group), but not in the cells edited by dCas9-Dnmt3a with a control scrambled sgRNA (dC-D + Scr group) or by dCas9-dead Dnmt3a with G4C2-targeting sgRNA (dC-dD + G4C2 group), suggesting that methylating G4C2 repeats led to a significant reduction of RNA foci. When we examined the expression of *C9orf72* including the three transcriptional variants illustrated in **Fig 1F** and the total level of *C9orf72* transcripts by qPCR, we were surprised to find no significant change of expression for all transcriptional variants but a trend of upregulation (not statistically significant) in the edited C9-ALS iPSC (**Fig 1G**). In addition, we examined C9orf72 protein level by Western blot and did not find significant changes among these groups (**Fig 1H**).

### G4C2 repeat contraction by dCas9-Dnmt3a and dCas9-dead Dnmt3a

To investigate the underlying mechanism for the reduction of RNA foci in the edited C9-ALS cells, we performed targeted long-read sequencing via PacBio (Puretarget) to examine the G4C2 repeats after editing. A total of 5 groups were examined, including unedited C9-ALS iPSC, its isogenic counterpart (G4C2Δ), C9-ALS iPSC edited with dCas9-Dnmt3a (dC-D), C9-iPSC edited with dCas9-dead-Dnmt3a (dC-dD), and tissue from a non-ALS control patient brain. As shown in **Fig 2A**, we confirmed that repeats are specifically methylated in dC-D edited cells but not in other groups, as only the dC-D group presents average methylation probability > 0.5 while the other groups show values < 0.5. Of great surprise was repeat contraction in cells edited by dC-D in which the hundreds of G4C2 repeats were reduced to about 50 as represented in the waterfall plot in **Fig 2B** and quantified by the repeat length sizing in **Fig 2C**. The shortened G4C2 DNA repeats in the *C9orf72* locus provide a possible explanation for the reduction of RNA foci in dC-D edited C9-ALS iPSC observed in **Fig 1E**. Intriguingly, we observed that G4C2 repeat was also contracted in the dC-dD group to a lesser extent compared to the dC-D group in this C9-ALS iPSC line (**Fig 2C**).

**Figure 2.**
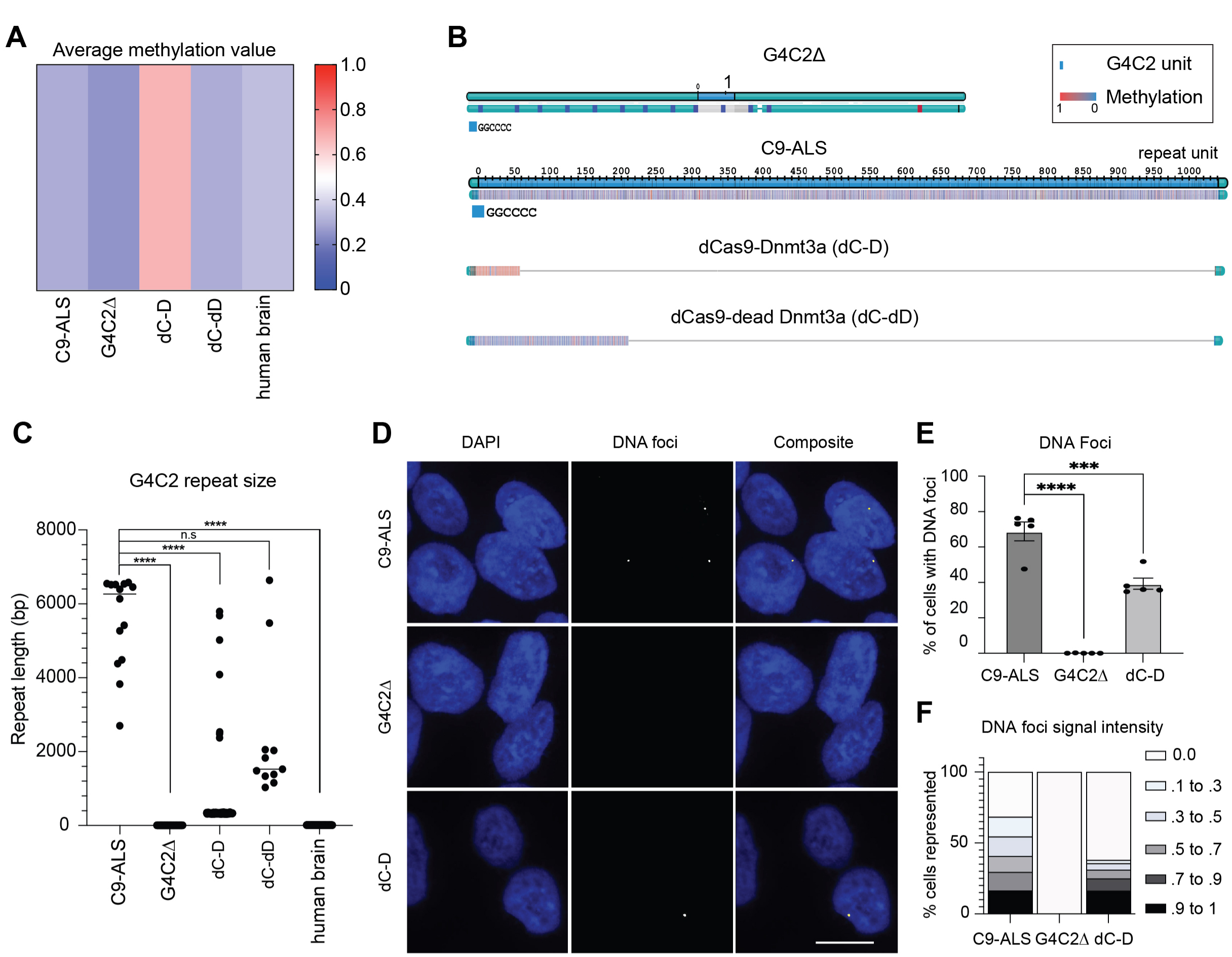
Repeat contraction in edited C9-ALS iPSC. A. Heat map from long-read sequencing showing the average methylation level of G4C2 repeats in control and edited C9-ALS iPSC and a human healthy brain tissue control. B. Representative mutant allele by waterfall plot from long-read sequencing of these cells. C. Allele length quantification of G4C2 repeats in these cells (N=11-309 long reads per group. Each dot represents an individual full-length read; horizontal lines represent the mean. **** P < 0.0001, Kruskal-Wallis test with Dunn’s post-hoc analysis). D. Representative image of DNA FISH for the G4C2 repeats in these cells (Scale bar = 25μm). E. Quantification of the percentage of cells positive for a G4C2 DNA FISH focus (N=5; shown is the mean percentage ± SEM of biological replicates; *** P<0.005, **** P<0.0001, One-way ANOVA with Dunnett’s post hoc analysis). F. Quantification of brightness intensity of the foci in cells in E (N=5).

To validate this surprising observation on G4C2 repeat contraction with another independent method, we performed DNA FISH enabling us to visualize the G4C2 repeat at a single cell resolution as reported previously^39^. As shown in **Fig 2D** and quantified in **Fig 2E**, the percentage of cells with detectable DNA foci was significantly reduced following dC-D editing of the G4C2 repeats. We also quantified the fluorescence intensity of the foci, a suggestion of number of probes bound and thus a potential indicator of repeat length, and found an accordance of foci intensities in **Fig 2F**, suggesting a progressive shrinking of repeat size. This DNA FISH result confirmed the contraction of G4C2 repeats by dCas9-Dnmt3a. In summary, long-read sequencing and DNA foci imaging results suggest that the reduction of RNA foci in edited C9-ALS iPSC is likely due to contraction and methylation of G4C2 repeats at the DNA level.

To validate the G4C2 repeat contraction in other C9-ALS iPSC line, we edited another established C9-ALS line^27^ with about 1000-1200 G4C2 repeats that differs from the 800-1000 G4C2 repeats in the first edited C9-ALS line. We performed the same editing experiment and confirmed G4C2 repeat contraction by long-read sequencing as shown in Supplementary **Fig S2**. Interestingly, we noticed a more potent contraction in the dCas9-dead Dnmt3a (dC-dD) group compared to dCas9-Dnmt3a group (dC-D) in this line, suggesting methylation of G4C2 might not be required for contraction. Consistent with this hypothesis, we did not observe a correlation between DNA methylation level and repeat length of G4C2 repeats upon dCas9-Dnmt3a editing (Supplementary **Fig S3**).

### Mechanism of G4C2 repeat contraction

Intrigued by the observation that dC-dD can also induce repeat contraction, we sought to test whether dCas9 alone is capable of contracting G4C2 repeats. To enable temporal control of dCas9 expression, we introduced a doxycycline (Dox)-inducible expression of dCas9 fused with a BFP mark (dCas9-BFP) and G4C2 target sgRNA into the C9-ALS iPSC via lentiviral transduction. As shown in **Fig 3A**, we detected significant repeat contraction after three days of Dox treatment, with further contraction observed by Days 6-9, suggesting dCas9 alone can induce G4C2 repeat contraction. Since dCas9 has no catalytic activity, we next tested whether the expression level of dCas9 affects repeat contraction. Following titration of Dox concentration, we achieved a gradient expression of dCas9 as measured by FACS of BFP mark signal and qPCR of dCas9 RNA (**Fig 3B**). As shown in **Fig 3C**, higher expression level of dCas9 resulted in more significant contraction while ultra-low expression of dCas9 by 0.0625 ug/ml Dox treatment did not induce significant contraction after three days of Dox treatment, suggesting contraction rate correlates with dCas9 editor expression. Next, we examined whether the contracted G4C2 repeats are stable without dCas9 editor. We confirmed the absence of dCas9 editor through FACS analysis of BFP signal after withdrawing Dox (**Fig 3D**). As shown in **Fig 3E**, we found that the repeats remained contracted after ten days of Dox withdrawal, suggesting that contracted G4C2 repeats can be stably maintained in the absence of dCas9 editor.

**Figure 3.**
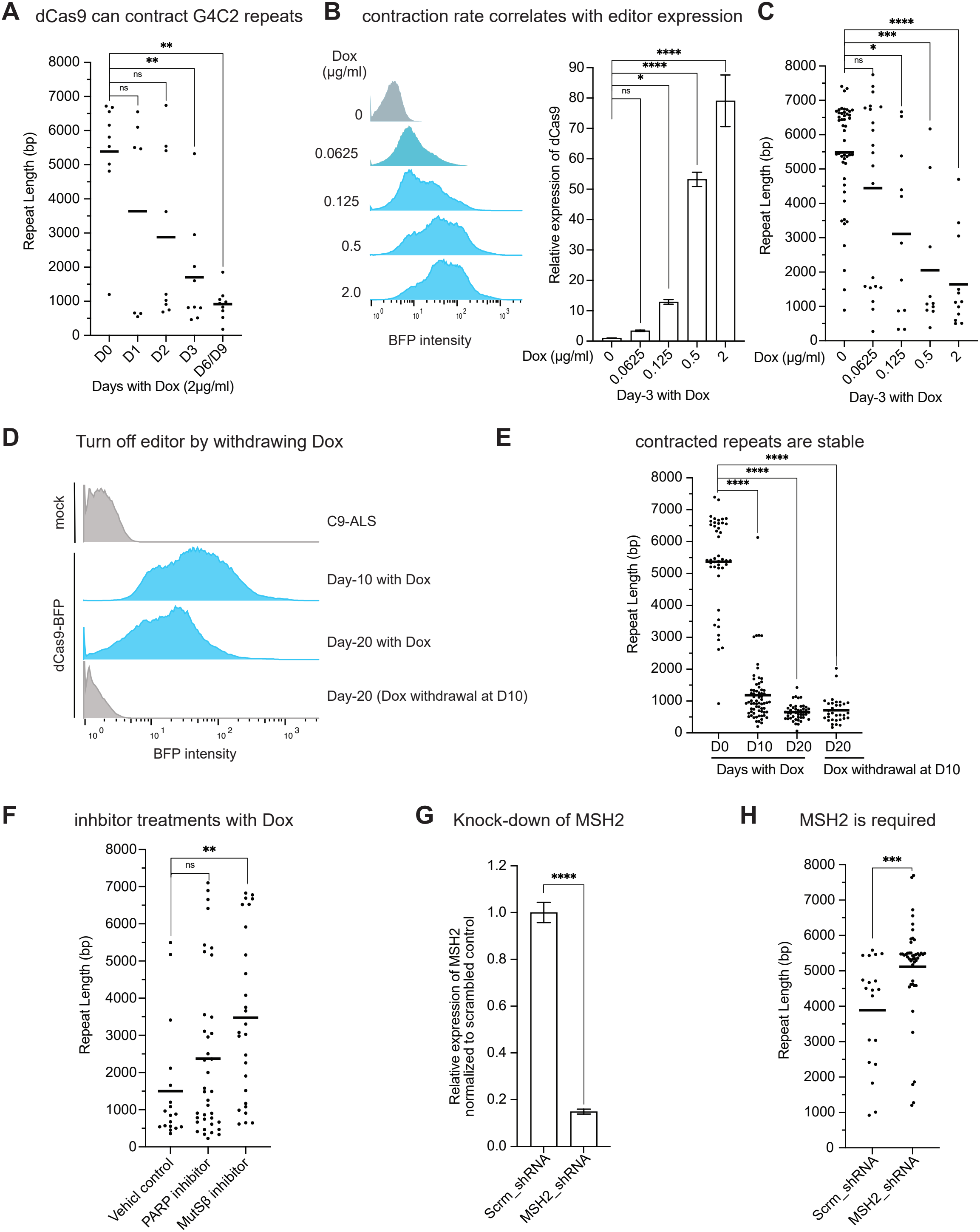
Mechanism of repeat contraction. A. Long-read sequencing analysis of G4C2 repeat length in FACS sorted C9-ALS iPSC following dCas9-BFP induction with 2 μg/mL doxycycline (Dox) for 0, 1, 2, 3, 6, and 9 days. (N=7-9 long reads per group. Each dot represents an individual full-length read; horizontal lines represent the mean. n.s., not significant; ** P<0.01, Kruskal-Wallis test with Dunn’s post hoc analysis). B. Left, representative flow cytometry histograms of dCas9-BFP expression after 3 days of induction with different Dox concentrations. Right, qPCR analysis of dCas9 mRNA levels under the same conditions. (Data are presented as mean ± SD of three replicates. n.s., not significant; *P < 0.05; ****P < 0.0001, One-way ANOVA with Dunnett’s post-hoc analysis). C. Long-read sequencing analysis of G4C2 repeat length under the same conditions in (B). (N=10-47 long reads per group. Each dot represents an individual full-length read; horizontal lines represent the mean. n.s., not significant; *P<0.05; ***P < 0.001; ****P < 0.0001, Kruskal-Wallis test with Dunn’s post hoc analysis). D. Representative flow cytometry histograms of dCas9-BFP expression following induction with 2 μg/mL Dox treatment and withdrawal as indicated by the labels. E. Long-read sequencing analysis of G4C2 repeat length in cells following dCas9 induction with 2 μg/mL Dox treatment and withdrawal. First three groups were collected on days 0, 10 and 20 after Dox. The last group was withdrawn of Dox on day 10 and cells were cultured for another 10 days. (N=32-67 long reads per group. Each dot represents an individual full-length read; horizontal lines represent the mean. ****P < 0.0001, Kruskal-Wallis test with Dunn’s post hoc analysis). F. Long-read sequencing analysis of G4C2 repeat length in sorted cells after 3 days of dCas9 induction with 0.5 μg/mL Dox in the presence of individual small-molecule inhibitors and vehicle control. (N=18-38 long reads per group. Each dot represents an individual full-length read; horizontal lines represent the mean. n.s., not significant; **P<0.01, Kruskal-Wallis test with Dunn’s post hoc analysis). G. qPCR analysis of MSH2 mRNA levels in C9-ALS iPSCs expressing MSH2-targeting or scrambled control shRNAs. (Data are presented as mean ± SD of three replicates. ****P < 0.0001; Student’s *t* test). H. Long-read sequencing analysis of G4C2 repeat length in sorted cells after 3 days of Dox induction. (N=19-46 long reads per group. Each dot represents an individual full-length read; horizontal lines represent the mean. ***P < 0.001, Mann-Whitney U test).

Since the dynamic contraction and expansion of nucleotide repeats are mechanistically linked to DNA repair ^40,41^, we sought to examine which DNA repair activity is involved in G4C2 repeat contraction. We applied a panel of inhibitors targeting distinct repair activities: the PARP inhibitor KU-0058948 for single-strand break and base excision repair^42^, and the MutSβ inhibitor Compound-1^43,44^ for DNA mismatch recognition and repair, to the C9-ALS cells in the presence of Dox for three days. As shown in **Fig 3F**, we found inhibition of MutSβ significantly attenuated the repeat contraction compared to vehicle control group, but not other inhibitor, suggesting MutSβ in the DNA mismatch repair (MMR) pathway is involved in repeat contraction. To confirm this finding by genetic approach, we generated shRNA targeting MSH2, the core component of MutSβ in MMR. When MSH2 expression was reduced to less than 20% of scrambled shRNA control group (**Fig 3G**), repeat contraction was significantly slowed down in the presence of Dox (**Fig 3H**). Thus, pharmacologic inhibition and genetic knock-down experiments suggest MutSβ in MMR is involved in G4C2 repeat contraction induced by editing.

Besides testing dCas9, we also examined whether G4C2 targeting sgRNA alone can induce repeat contraction since its target RNA sequence is complementary to the G4C2 DNA sequence. We introduced G4C2 targeting sgRNA alone into C9-ALS iPSC via lentiviral transduction, but found no contraction of the G4C2 repeats by long-read sequencing (Supplementary **Fig S4**), suggesting both dCas9 and G4C2 target sgRNA are required to induce repeat contraction.

### Minimal off-target effects of dCas9-Dnmt3a

The presence of the G4C2 sgRNA targeting sequence CGGGGCCGGGGCCGGGGCCGNGG in other genomic loci raises concerns regarding off-target effects of the dCas9-Dnmt3a/sgRNA tool we used. We sought to evaluate the off-target effects associated with methylation editing of G4C2 repeats in the *C9orf72* locus. First, we demonstrated the enrichment of dCas9-Dnmt3a editor at the targeted *C9orf72* locus compared to *FMR1* locus carrying a similar repeat sequence consisting of CGG by a ChIP-qPCR experiment as shown in **Fig 4A**, confirming the targeting specificity of dCas9-Dnmt3a with G4C2 sgRNA. Then, we examined the genome-wide binding sites for dCas9-Dnmt3a with G4C2 targeting sgRNA via ChIP-seq using edited C9-ALS iPSC. As shown in **Fig 4B** and listed in Supplemental **Table S1**, our ChIP-seq identified a total of 1,069 genome-wide binding sites for dCas9-Dnmt3a. Due to the extreme repetitive nature of G4C2 in the *C9orf72* locus of C9-ALS iPSC, we are not able to map the reads matching pure G4C2 repeats back to the *C9orf72* locus^45,46^. Only the reads flanking the G4C2 repeats in *C9orf72* can be mapped and are shown as an enrichment peak (Supplementary **Fig S5A**). Nevertheless, HOMER-based sequence motif analysis showed the C4G2 motif, a complementary sequence for G4C2 repeats, as being most enriched in the identified binding sites (**Fig 4C**), suggesting a strong binding of dCas9-Dnmt3a to the targeted G4C2 repeats.

**Figure 4.**
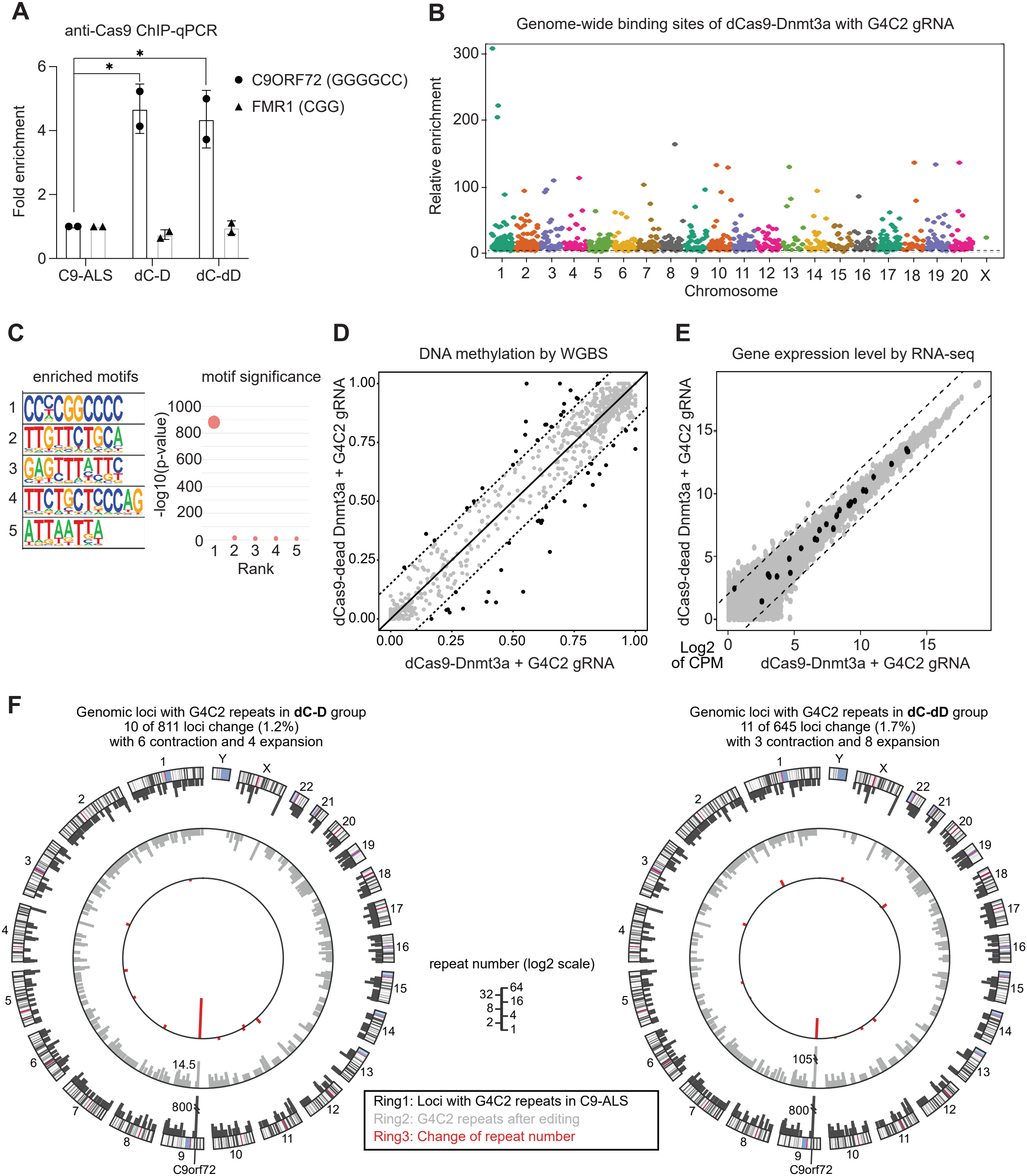
Off-target analysis for edited C9-ALS iPSC. A. ChIP-qPCR using anti-Cas9 antibody showing the enrichment of dCas9-Dnmt3a (dC-D) or dCas9-dead Dnmt3a (dC-dD) at the target *C9orf72* site with G4C2 repeats compared to the non-targeted *FMR1* site with CGG repeats (N=2; shown is the mean of fold change ± SD of biological replicates. *P < 0.05, Student’s *t*-test). B. ChIP-seq showing the genome-wide binding sites for dCas9-Dnmt3A with the G4C2 target sgRNA. C. HOMER motif analysis of ChIP-seq peaks showing the top 5 enriched motifs identified with associated p-values. D. Whole genome bisulfite sequencing (WGBS) showing the DNA methylation levels of binding sites for dCas9-Dnmt3a and dCas9-dead Dnmt3a with the same G4C2 target sgRNA. (N=3; shown is the mean methylation level of binding sites) E. Expression of genes associated with dCas9-Dnmt3a binding sites examined by RNA-seq. (N=2; shown is the mean of expression level). The dashed lines represent a four-fold change of gene expression, not a statistical significance threshold. F. Circos plots of genome-wide G4C2 repeat containing loci in the C9-ALS iPSC line before and after editing. Outer ideograms show chromosome cytobands. **Ring 1** (dark grey), showing repeat number at each of 884 G4C2 repeat containing loci in the unedited C9-ALS iPSC, plotted on a log2 scale (1–64 units). The C9orf72 mutant allele exceeds the scale are truncated with a break mark (//) and labeled with the repeat number. **Ring 2** (light grey), showing repeat number after editing by dCas9-Dnmt3a (left panel) or dCas9-dead Dnmt3a (right panel) measured by long-read WGS. **Ring 3** (red), red bars showing loci with a changed repeat number before and after editing; bar length represents the change of repeat number in log2 scale, with inward bars indicating contractions and outward bars expansions. The G4C2 repeats in the C9orf72 locus are the most contracted loci in both groups.

To evaluate the potential off-target effect of dCas9-Dnmt3a binding on the genome-wide methylation, we performed whole genome bisulfite sequencing (WGBS) in C9-ALS iPSC edited by dCas9-Dnmt3a (experimental group) or dCas9-dead-Dnmt3a (control group) with the same G4C2 target sgRNA. Our WGBS experiment included three biological replicates for each group, and covered 15,163,287 CpG sites in the human genome. The average CpG methylation level in the experimental group and control group was the same (78%; Supplementary **Fig S5B**), and 99.63% of these 15,163,287 CpG sites showed no significant change in DNA methylation level (Supplementary **Fig S5C**), suggesting no alteration in the overall DNA methylation by dCas9-Dnmt3a. Next, we examined if methylation levels of these dCas9-Dnmt3a binding sites were altered in the edited cells. As shown in **Fig 4D** and listed in Supplemental **Table S2**, 54 of the 1,069 binding sites (highlighted in black dots) showed significant changes in DNA methylation (adjusted *P* value < 0.01, methylation difference > 15%), indicating a relative high specificity of DNA methylation editing towards G4C2 repeats mediated by dCas9-Dnmt3a, likely attributed to the repetitive nature of the ∼800 G4C2 repeats in the *C9orf72* locus that were enriched with dCas9-Dnmt3a editor proteins. Nevertheless, we further examined the expression level of genes associated with these 54 dCas9-Dnmt3a binding sites by RNA-seq with all the gene expressions listed in Supplemental **Table S3**. As shown in **Fig 4E** and listed in Supplemental **Table S4**, none of these genes (highlighted in black dots) showed a significant change of expression level (adjusted *P* value < 0.05, fold change > 1.5), suggesting that dCas9-Dnmt3a binding did not influence the transcription of these genes. Besides these associated genes, we examined the entire transcriptome and identified 30 differentially expressed genes (DEGs, adjusted *P* value < 0.05, fold change > 1.5, listed on Supplemental **Table S5**) in edited C9-ALS iPSCs. We performed over-representation analysis (hypergeometric test with Benjamini–Hochberg correction) using pathway database (Reactome, WikiPathways, BioCarta, NCI-PID, PANTHER, SMPDB, PathWhiz, and MSigDB Hallmark; pathways of 5–600 genes), and found no significant pathway over-representation (all adjusted p > 0.05 after excluding terms supported by fewer than three genes). Among these 30 DEGs, we found that 6 of them carry differentially methylated regions (DMR) in promoters. Out of these 6 genes, 4 genes were up-regulated with promoter hypomethylation (*UTY, QPCT, ZFP42, AL354821.1*), 1 up-regulated gene with promoter hypermethylation (*AP1M2*), and 1 down-regulated gene with promoter hypermethylation (*ACTL8*). Since the promoters of these 6 genes were not bound by dCas9-Dnmt3a, the altered methylation is unlikely due to the off-target editing by dCas9-Dnmt3a. In addition, none of these 6 genes have been linked to C9-ALS/FTD.

Given the G4C2 repeat contraction after dCas9-Dnmt3a editing, we also assessed potential off-target contraction on the DNA level. We first examined genomic loci containing G4C2 repeats (tandem repeat number ≥ 2) in the C9-ALS iPSCs by long-read whole genome sequence (WGS), yielding 884 G4C2-repeat loci with ≥10 reads allowing for calculation of repeat numbers as shown on Ring 1 of the circos plots in **Fig 4F**. We then measured the repeat numbers of these loci in dC-D and dC-dD groups by long-read WGS. As shown on Ring 2 of the circos plots in **Fig 4F**, we were able to examine 811 loci among 884 in the dC-D group and 645 loci among 884 in the dC-dD group with a minimal 3x coverage. Among the 811 loci in dC-D, repeat numbers in 801 loci (98.8%) remained consistent, and only 10 loci (1.2%) showed altered repeat numbers (Ring 3 of left circos plot in **Fig 4F**): 4 expansions (one locus 3→5.5, one locus 2→3, two loci 3→4 units) and 6 contractions (*C9orf72* locus 800→14.5 units, one locus 5→4, two loci 4→3, two loci 3→2 units). Similarly, among the 645 loci in dC-dD, 634 loci (98.3%) showed no change in repeat numbers and only 11 loci (1.7%) held changes (Ring 3 of the right circos plot on **Fig 4F**): 8 expansions (one locus 3→4.5, one locus 3→4, one locus 2→4, one locus 2→3.5, one locus 3→3.5, three loci 2→3 units) and 3 contractions (*C9orf72* locus 800→105 units, two loci 4→3.5). For both groups, C9orf72 locus held the largest contraction, supporting high specificity at the DNA levels.

In summary, integrative analyses of ChIP-seq, WGBS, RNA-seq, and long-read WGS confirmed specific editing of the targeted G4C2 repeat expansion in the *C9orf72* locus without detectable off-target effect at the transcriptional level in edited C9-ALS iPSC.

### Functional rescue of C9-ALS motor neurons

Next, we sought to evaluate the rescue effect of C9-ALS motor neurons by editing of G4C2 repeats. A well-established differentiation protocol^47^ was used to generate motor neurons (MNs) from C9-ALS iPSC as illustrated in Supplementary **Fig S6A**. The induced MNs were immunofluorescence (IF) stained with a range of markers to verify both identity and maturity. As shown in **Fig 5A** and quantified in **5B**, we obtained high quality MNs as roughly 80% of cells were double-positive for MN specific transcription factors *HB9* and *ISL1/2* ^48^. Subsequent qPCR confirmed up-regulation of these MN markers and down-regulation of the pluripotency factors in MNs (Supplementary **Fig S6B**). To ensure maturation of generated MNs, we maintained the cells in culture for additional 5-7 days post-differentiation. Co-IF staining of neuronal marker TUJ1 and mature MN marker choline acetyl transferase (ChAT)^47^ in **Fig 5A** confirmed the maturation of MNs. RNA-seq revealed no detectable expression of mitosis and DNA-synthesis markers (**Fig S6D**), supporting a post-mitotic MN stage. We also confirmed that methylation status of CGI-1 and CGI-2 is retained in the differentiated cell state: MNs derived from C9-ALS iPSC are hypermethylated in CGI-1 and hypomethylated in CGI-2 while the isogenic control remains hypomethylated at both CpG islands (Supplementary **Fig S6C**).

**Figure 5.**
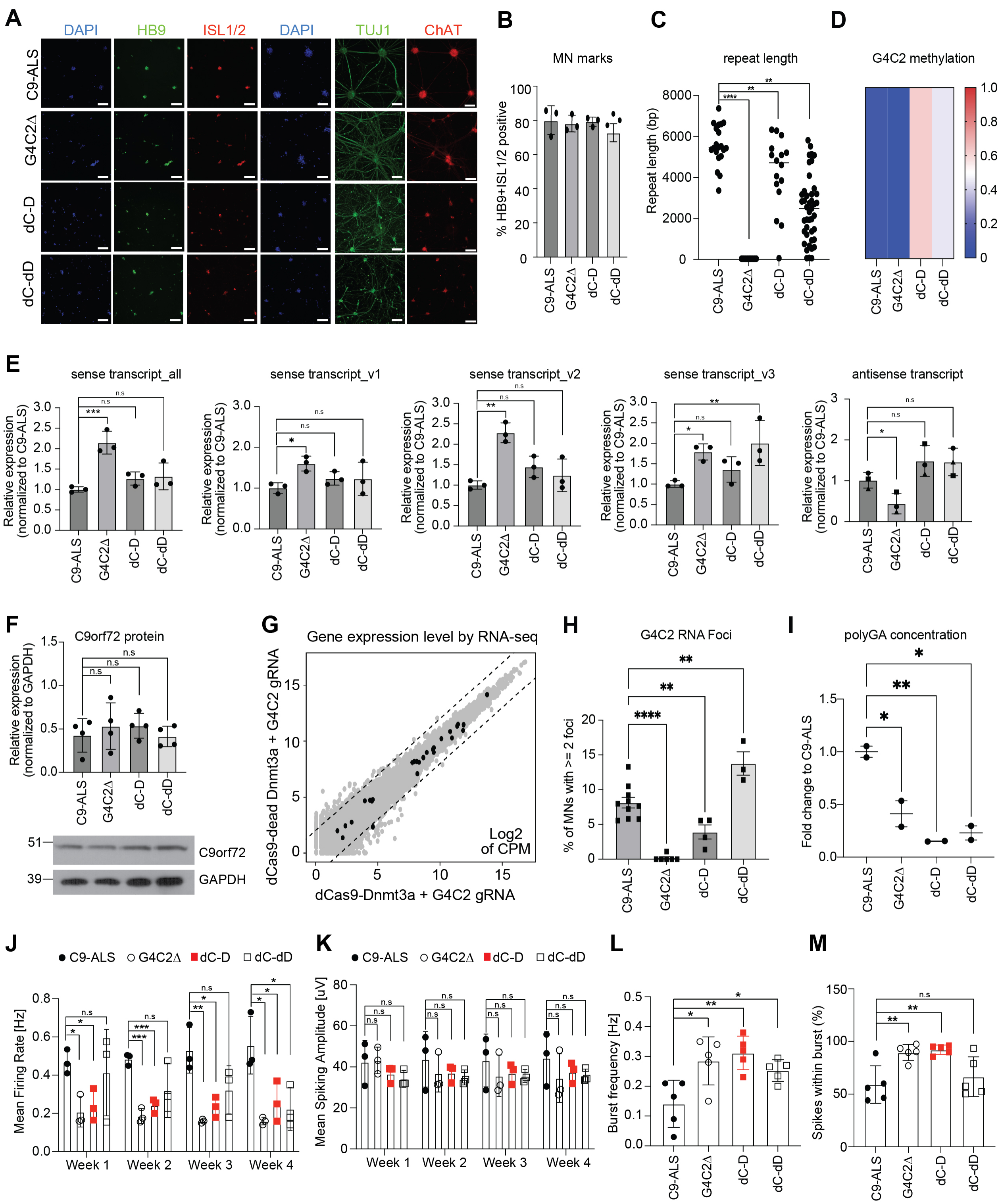
Characterization of edited C9-ALS motor neurons. A. Representative immunofluorescence images of motor neuron specific transcription factors HB9 (green) and ISL1/2 (red) alongside pan-neuronal marker TUJ1 (green) with respective counterstain DAPI (blue) in control and edited C9-ALS motor neurons (MN) at D3 post-differentiation. Images were acquired with a 20x objective. Scale bars, 100 µm B. Quantification for percentage of cells positive for the given marker (N=2-3, shown is mean percentage ± SD of biological replicates). C. Long-read sequencing showing the G4C2 repeats in controal and edited MNs at D3-5 post-differentiation (N=14-45 reads per group, each dot represents a full-length read; horizontal lines represent the mean. **P < 0.01, ****P < 0.0001, Mann-Whitney U test with Holm correction). D. Long-read sequencing showing the methylation status of G4C2 repeats in these MNs at D3-5 post-differentiation. E. qPCR analysis of C9orf72 transcriptional variant 1, 2, 3, the total sense transcripts, or the anti-sense transcripts using variant-specific primers in MNs at D3-D14 post-differentiation (N=3; shown is mean fold change ± SD of biological replicates. *P<0.05, **P<0.01, ****P<0.0001, One-way ANOVA with Dunnett’s post hoc analysis). F. Western blot analysis of protein levels of C9orf72 in MNs at D3-D14 post-differentiation (N=4; shown is mean relative expression to GAPDH ± SD of biological replicates. One-way ANOVA with Dunnett’s post hoc analysis). G. Expression of genes associated with dCas9-Dnmt3a binding sites examined by RNA-seq of MNs at D14 post-differentiation. (N=2; shown is the mean of expression level). The dashed lines represent a four-fold change of gene expression, not a statistical significance threshold. H. Quantification of the percentage of cells expressing 2 or more sense RNA foci in MNs at D3-D14 post-differentiation (N=4-10; shown is the mean percentage ± SEM of biological replicates; **P < 0.01, ****P < 0.0001, One-way ANOVA with Dunnett’s post-hoc analysis) I. Concentration levels of poly-GA by Meso Scale Discovery immunoassay in MNs at D14 post-differentiation (N=2; horizontal lines represent the mean of fold change and error bars represent the SD of biological replicates. *P<0.05, **P<0.01, one-way ANOVA with Dunnett’s post hoc analysis). J. Multielectrode array (MEA) showing the mean firing rate in MNs across four weeks (N=3; Shown is the mean ± SD of biological replicates. **P<0.01, ***P<0.001, ****P<0.0001, 2-way ANOVA with Dunnett’s post hoc analysis). K. MEA showing the mean spike amplitude in MNs across four weeks (N=3; shown is the mean ± SD of biological replicates. 2-way ANOVA with Dunnett’s post hoc analysis). L. MEA showing burst frequency (N= 5; shown is the mean ± SD of biological replicates. **P<0.01, One-way ANOVA with Dunnett’s post hoc analysis) in MNs. M. MEA showing bursts with spikes percentage (N=5; shown is the mean ± SD of biological replicates. **P<0.01, One-way ANOVA with Dunnett’s post hoc analysis) in MNs.

After confirming robust expression of dC-D or dC-dD with G4C2 target sgRNA in these C9-ALS MNs (**Fig S6E**), we first examined the G4C2 repeats by long-read sequencing. As shown in **Fig 5C**, a significant repeat contraction was detected in dC-D and dC-dD groups, and the remaining G4C2 repeats were methylated in dC-D group (**Fig 5D**). Then, we examined the expression of *C9orf72* including three transcriptional variants, the total transcripts, antisense transcript, and the protein level in these MNs. As shown in **Fig 5E**, we detected no statistically significant changes of these transcripts in edited groups compared to mock control group, except transcriptional V3 showing an increase in the dC-dD group. There is a trend towards upregulation of the C9orf72 protein in the dC-D group (**Fig 5F**), but statistically non-significant. In addition, we examined the expression of genes associated with the 54 dCas9-Dnmt3a binding sites identified in **Fig 4D** via RNA-seq. As shown in **Fig 5G**, no significant change of the expression of these genes were detected in edited C9-ALS MNs, confirming the specificity of editing by dCas9-Dnmt3a in C9 MNs.

Given RNA foci are a key molecular phenotype of the C9-ALS condition, we performed RNA FISH to examine the percentage of RNA foci in these C9-ALS MNs. As shown in **Fig 5H**, the percentage of MNs with RNA foci was significantly reduced in dC-D edited cells compared to mock control, but not in the dC-dD group, suggesting methylation of G4C2 repeats contributes to the suppression of RNA foci formation. As dipeptide repeat proteins (DPRs) are another hallmark for the toxic gain-of-function molecular defect in C9-ALS, we also performed Meso Scale Discovery (MSD) immunoassay to quantify DPRs in these MNs. As shown in **Fig 5I**, poly-GA DPRs were decreased in dC-D edited MNs to the level similar to isogenic control MNs. These results showed the two molecular hallmarks of C9-ALS, RNA foci and DPR levels, were significantly reduced after editing of G4C2 repeats by dC-D.

Lastly, we examined the electrophysiological properties of edited C9-ALS MNs using Maxwell high-resolution microelectrode assay (MEA) assay. These MNs were plated onto MEA plates and recorded over a period of one month. As shown in **Fig 5J**, we observed that C9-ALS MNs displayed hyperexcitability that is retained over the entire assay period compared to isogenic MNs as measured by mean firing rate, and the dC-D edited MNs showed early rescue from hyperexcitability at levels similar to the isogenic control MNs when compared the dC-dD group. All groups show similar average voltage potential measured by mean spiking amplitude (**Fig 5K**), adding confidence to this rescue effect for these hyperexcitability patterns. Furthermore, we found that edited MNs displayed improved synaptic communication and network activity compared to mock C9-ALS MNs. As shown in **Fig 5L**, higher burst frequencies are recorded in edited MNs at comparable levels with the isogenic control. Spikes within burst readings reflect the same trend for the dC-D group, but dC-dD failed to completely reverse this defect (**Fig 5M**). In summary, these MEA data suggest that dC-D editing of G4C2 repeats restores electrophysiological defects associated with C9-ALS MNs and dC-dD partially rescues these defects, suggesting both contraction and methylation of G4C2 repeats contribute to the functional rescue of C9-ALS MNs.

### Methylation editing of C9 mouse model

Although the C9-ALS iPSC and MN models provide crucial data for approaching our research question, it is limited in that they cannot replicate the cellular complexity of the *in vivo* environment. To address this gap, we utilized an established C9-ALS/FTD mouse model in which a single copy of the human *C9orf72* gene with approximately 500 G4C2 repeats plus upstream and downstream flanking sequences, is inserted into the mouse genome via a human bacterial artificial chromosome (BAC) ^34^, referred as “C9” mice in this paper. We first examined the methylation status of the human *C9orf72* locus in this mouse model prior to editing. Using amplicon sequencing, we observed virtually no methylation across both CGI-1 and CGI-2 in C9 mouse brain samples as shown in **Fig 6A**. This CGI-1 hypomethylation result is in contrast with the C9-ALS iPSC and MNs result in which about 50% methylation can be detected at CGI-1 (**Fig 1B**). Using long-read sequencing, we assessed the repeat length and methylation status of the G4C2 repeats in the C9 mouse brain. As shown in **Fig 6B**, we found inherent mosaicism with repeat sizes ranging from 394 to 644 G4C2 repeats with an average of 471. The repeat region was largely unmethylated except for a small subset of cells, leading us to perform a similar DNA methylation editing by dCas9-Dnmt3a as we did for C9-ALS iPSC.

**Figure 6.**
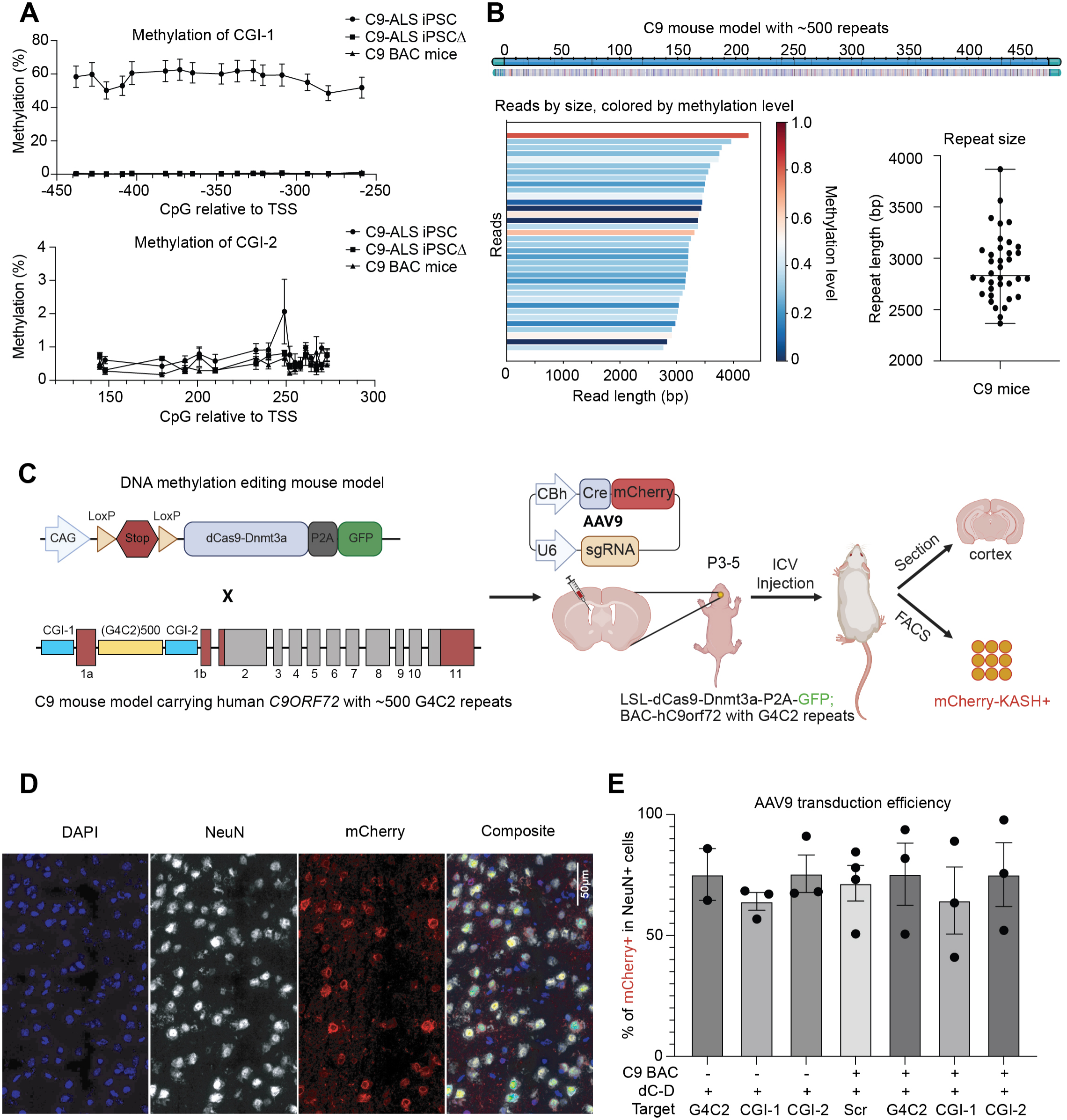
A BAC mouse model of C9-ALS serves as our in vivo model. A. Amplicon sequencing of CGI-1 and CGI-2 methylations using C9-ALS iPSC, isogenic control, and C9 mouse brain (N=3, shown is the mean percentage ± SD of biological replicates). B. Long-read sequencing of the G4C2 repeat length and methylation using C9 mouse brain in A. C. Scheme to edit mice carrying DNA methylation editor (dCas9-Dnmt3a) and human C9orf72 with ∼500 G4C2 repeats. Delivery of sgRNA by AAV9 by ICV injection for in vivo methyaltion editing. D. Immunofluorescence for mCherry, a marker expressed with the injection of AAV that carries the sgRNA and activating Cre recombinase, as well as neuronal marker NeuN. E. Quantification of NeuN cells that are mCherry positive in the cortical region of edited C9 mice and control mice without C9-BAC. (N=2-4; shown is the mean percentage ± SEM of biological replicates).

To enable efficient DNA methylation editing *in vivo*, we crossed this C9 mouse line with a DNA methylation editing mouse line carrying a Cre-dependent dCas9-Dnmt3a cassette at the *Rosa26* locus (LoxP-stop-LoxP-dCas9-Dnmt3a-P2A-GFP) as characterized in another paper from our lab^35^. As illustrated by the experimental scheme in **Fig 6C**, in order to target the *C9orf72* locus for methylation editing *in vivo*, pups were generated by crossing the C9 mouse line with the LoxP-stop-LoxP-dCas9-Dnmt3a mouse line. These pups were injected via the intracerebroventricular (ICV) route between postnatal day 3 and day 5 (P3-5) with an AAV9 expressing Cre with an mCherry fluorescence marker protein tagged by a nuclear envelope insertion sequence KASH allowing for FACS isolation of positive nuclei and a sgRNA driven by a U6 promoter. Upon AAV injection, Cre induced the expression of the dCas9-Dnmt3a editor in transduced cells and the sgRNA guided the editor to the target *C9orf72* locus for DNA methylation editing *in vivo*.

The unmethylated status of CGI-1, CGI-2, and G4C2 in this C9 mouse model offers opportunities to examine their functional significance through DNA methylation editing. Thus, we also designed specific sgRNA to target CGI-1 and CGI-2 besides targeting the G4C2 repeats. We wanted to ensure there was no bias in transduction efficiency based on different target sgRNAs or C9 BAC-carrier status. Using mCherry as a readout of transduction via co-expression with the Cre, we performed an immunofluorescence assay for mCherry using cortical sections of edited mice. As we are interested in editing effects in neurons, we confined quantification to NeuN-positive cells. As shown in **Fig 6D** and quantified in **6E**, we found no difference in mCherry-positive cells between groups edited by a control scrambled sgRNA, and sgRNAs targeting CGI-1, CGI-2, or G4C2 repeats, suggesting no transduction bias among these groups. We also FACS isolated mCherry+ (edited) and mCherry- (unedited) nuclei from these mice and confirmed an increase of DNA methylation level at the targeted regions (CGI-1, CGI-2, and G4C2) in mCherry+ group compared to mCherry- group (Supplementary **Fig S7**). Thus, our *in vivo* model exhibited evidence of successful transduction following injection with AAV to induce methylation editing in vivo.

### Rescue of C9-ALS mice by dCas9-Dnmt3a editing

We examined whether methylation editing of CGI-1, CGI-2, or the G4C2 repeat could ameliorate C9-ALS-related phenotypes. As RNA foci are a hallmark phenotype successfully assessed in our *in vitro* context, we used RNA FISH to assay their presence in edited C9 mice. As shown in **Fig 7A** and quantified in **7B**, the percentage of cells with RNA foci was significantly reduced following G4C2 repeat methylation editing compared to the control group. Besides measuring sense RNA foci, we also examined the RNA foci formed by antisense transcription initiated from the G4C2 repeats. As shown in **Fig 7C**, we found that antisense RNA foci were significantly reduced after G4C2 editing. These results support the effect of G4C2 editing on reducing RNA foci in C9 mice.

**Figure 7.**
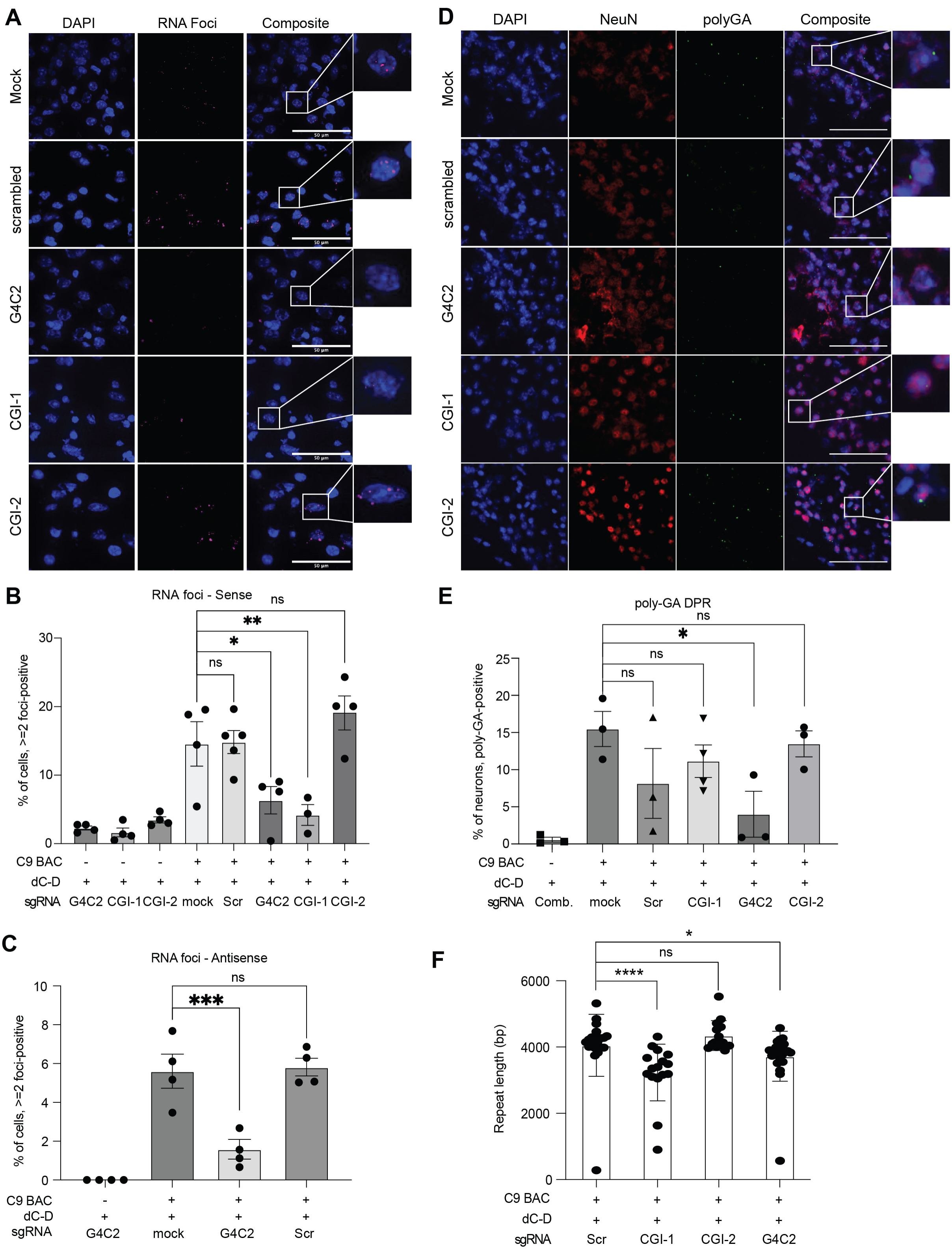
Methylation editing in C9 mice rescues the C9-ALS phenotypes. A. Representative images of RNA sense foci in the cortical region from each group of C9 mice edited by sgRNA targeting CGI-1, CGI-2, G4C2 repeats, and a non-targeting control (scrambled) using RNA FISH (scale bar = 50 μm.) B. Quantification of the percentage of cells expressing 2 or more sense foci in the cortex across all groups (N=3-5, shown is the mean percentage ± SEM of biological replicates; *P < 0.05, **P < 0.01, One-way ANOVA with Dunnett’s post-hoc analysis.) C. Quantification of the percentage of cells expressing 2 or more antisense foci in the cortex across all groups (N=4; shown is the mean percentage ± SEM of biological replicates; ***P < 0.001, One-way ANOVA with Dunnett’s post-hoc analysis.) D. Representative images of immunofluorescence staining for the dipeptide repeat protein poly-GA across all groups in the retrosplenial cortex. E. Quantification of the percentage of NeuN-positive cells expressing poly-GA across all groups (N=3-4; shown is the mean percentage ± SEM of biological replicates; *P < 0.05, One-way ANOVA with Dunnett’s post-hoc analysis) F. Long-read sequencing of edited neurons (mCherry+) isolated from the edited C9 mice (N=3. Each dot represents an individual full-length read; bar represents the mean and error bar represents SD. *P < 0.05, ****P < 0.0001, Kruskal-Wallis test with Dunn’s post-hoc analysis)

Then, we examined whether presence of DPRs, another key ALS/FTD molecular hallmark, was also rescued by DNA methylation editing *in vivo*. We performed an immunofluorescence assay for polyGA DPR using the brain sections from edited C9 mice and focused on analyzing the retrosplenial cortex, a region known to express abundant polyGA aggregates as previously reported ^49^. As shown in **Fig 7D** and quantified in **Fig 7E**, we observed a significant reduction of the percentage of NeuN-positive cells expressing polyGA in G4C2-edited mice. This observation confirmed the phenotypic rescue of DPRs by DNA methylation editing *in vivo*.

Last, we sought to examine whether methylation editing by dCas9-Dnmt3a induced the contraction of G4C2 repeat in the neurons *in vivo*. We isolated the edited nuclei (mCherry-positive) from C9 mouse cortex for each group through FACS and harvested high molecular weight DNA in order to perform long-read sequencing. As shown in **Fig 7F**, we found the G4C2 repeats were shorter in G4C2 edited mice (ranging from 565 to 4572 bp with an average of 3724 bp) as well as CGI-1 edited mice (ranging from 901 to 4313 with an average of 3233 bp) compared to the mice edited by the control scrambled sgRNA (ranging from 282 to 5319 with an average of 4055 bp). This result suggested the G4C2 repeat contraction can be induced by DNA methylation editing *in vivo*, although the level of repeat contraction *in vivo* is less pronounced than the contraction *in vitro* we detected in **Fig 2**.

Together, these data indicate that editing of the G4C2 repeats by dCas9-Dnmt3a can ameliorate the hallmark C9-ALS/FTD phenotypes in vivo.

## Discussion

Various CRISPR/Cas systems have been employed to target nucleotide repeat expansions at different levels, each with distinct consequences. Cas9-mediated double-strand breaks are used to excise repeat tracts, reducing hallmark molecular features in C9-ALS^36^, FXS^50^ and HD^51^, establishing that removal of the repeat is sufficient to reverse key phenotypes, though DSB-based excision carries the risk of irreversible and unintended DNA rearrangements^52^. Cas9 nickase targeted to the CAG/CTG repeats can induce contractions in HD and DM1 patient-derived neurons ^53,54^. RNA-targeting Cas13 avoids permanent genomic modification, and the compact size of some effectors such as Cas13d facilitates AAV packaging^55^, though collateral RNase activity may be exacerbated when targeting repetitive transcripts such as CTG repeats^56^. Here, we report a surprising finding that dCas9-Dnmt3a can contract and methylate the pathological repeat expansion of G4C2 that causes ALS and FTD, resulting in functional rescue of C9-ALS motor neurons. Our initial hypothesis was to silence the toxic transcript of C9orf72 with G4C2 repeats by dCas9-Dnmt3a-mediated methylation editing, but our results demonstrate that not only are G4C2 repeats methylated, but contracted repeats approach healthy repeat number range. Further mechanistic investigation reveals that dCas9 alone with G4C2 target sgRNA is sufficient in inducing repeat contraction, suggesting methylation is not required for contraction. Interestingly, although dCas9-dead Dnmt3a also induced repeat contraction, only a partial rescue of molecular and electrophysiological defects for C9-ALS motor neurons was observed, likely due to the failure on reduction of RNA foci by dCas9-dead Dnmt3a, suggesting methylation of G4C2 contributes to the functional rescue of C9 motor neurons. This observation is consistent with the unmethylated status of G4C2 repeats in C9-ALS patients that likely permits for the *C9orf72* transcripts containing G4C2 repeats, which eventually result in the formation of RNA foci as well as DPR by RAN translation, two hallmarks of C9-ALS/FTD pathology.

### Mechanistic insight for G4C2 repeat contraction

We found that G4C2 repeat contraction rate correlates with the expression level of dCas9 editor. This observation suggests that dCas9-mediated unwinding of double-stranded DNA may contribute to the contraction of G4C2 repeats, reminiscent of a previous report on dCas9-induced R-loop formation that triggers CGG repeat contraction in Fragile X syndrome^57^. Upon surveying a panel of chemical inhibitors for DNA repair activities, we found that inhibition of MutSβ, a recognition component in DNA mismatch repair (MMR) pathway, can attenuate the contraction process. Further genetic experiment by shRNA knockdown of the key component of MSH2 in MutSβ confirms a critical role of MMR in mediating G4C2 repeat contraction. Interestingly, MSH2 is found to be involved in the CGG repeat contraction in Fragile X iPSC^57^. Nevertheless, our phenotypical characterization of the edited C9-ALS/FTD motor neurons and mouse model showed a successful rescue of two molecular hallmarks including RNA foci and DPR production *in vitro* and *in vivo*. Given the well-established pathology associated with RNA foci and DPR, we expect abolishment of these two gain-of-function toxicities will slow down the initiation and progression of C9-ALS/FTD upon dCas9-Dnmt3a editing.

It did not escape our attention that other diseases caused by nucleotide repeat expansion mutations could be studied using a similar strategy to test whether dCas9-Dnmt3a or dCas9 alone can shorten the pathological repeats to a range observed in healthy or asymptomatic individuals. Our application of dCas9-Dnmt3a to C9-ALS/FTD provides a proof-of-concept study to illustrate how to safely correct nucleotide repeat expansion using both *in vitro* iPSC and *in vivo* mouse models. Applications of this tool to other nucleotide repeat expansion mutations will likely require a deep understanding of disease pathology to enable evaluation of rescue effect as well as a faithful animal model to examine *in vivo* efficacy to rescue disease-relevant phenotype.

## Author Contributions

J.H., R.G. and X.S.L. conceived the idea for this project. J.H., R.G., S.C., J.Q., N.S., and X.S.L. designed the experiments. J.H., R.G., S.C., J.Q., and X.S.L. performed the experiments. L.E.L.R. and L.P.W.R. provided GA antibody and performed IF staining, M.C. and A.M.I. performed the MSD quantification of GA DPR. S.L., J.H. and K.F. packaged AAV9 virus for sgRNA. J.H., R.G., S.C., J.Q., and X.S.L. interpreted the data, and wrote the manuscript with input from all the other authors.

## ACKNOWLEDGMENTS

We thank Dr. Britt Adamson and Yangwode Jing at Princeton University for generously providing the MutSβ inhibitor cmpd1 and for helpful discussions regarding its use. We thank M. Kisser at Columbia Stem Cell Initiative, Wan-I Kuo at the Columbia Center for Translational Immunology (CCTI) for FACS and X. Xu in Dr. Chao Lu’s lab at Columbia University Medical Center for helping with sonication in ChIP-seq. We thank C. Chuan at the Flow Cytometry Core and T. Swayne at the Confocal and Specialized microscopy core at the Herbert Irving Cancer Center for technical assistance. We thank B. Corneo and D. Sirabella at the Columbia Stem Cell Core Facility for their training and guidance on motor neuron generation. We thank A. Easton from The Target ALS Foundation for access to their Data Engine and interpretation. This study was supported by NIH-R01NS126185 grant and MIND award from Pershing Square Foundation. K.F. is a SAB member for Epitor Therapeutics. X.S.L. is a co-founder of Epitor Therapeutics.

## Methods and Resources

### KEY RESOURCES TABLE

| **REAGENT or RESOURCE** | SOURCE | IDENTIFIER |
|---|---|---|
| **Antibodies** |  |  |
| Mouse monoclonal anti-Cas9 (IF staining) | Active Motif | Cat#61577 (7A9-3A3) |
| Mouse monoclonal anti-Cas9 (ChIP) | Active Motif | Cat#61757 (8C1-F10) |
| Rabbit polycloncal anti-Cas9 (IF) | Encor Biotech | Cat# RPCA-CAS9-Sp |
| Rabbit monocloncal anti-GAPDH | Cell Signaling | Cat# 2118 (14C10) |
| Chicken polyclonal anti-GFP | Aves Labs | Cat#GFP-1020 |
| Mouse monoclonal anti-DsRed2 | Santa Cruz Biotechnology | Cat#sc-101529 |
| Guinea-pig polyclonal anti-NeuN | Synaptic Systems | Cat#266004 |
| Mouse Anti-NeuN Alexa Fluor™488 conjugated | Sigma Aldrich | Cat#MAB377X |
| Monoclonal polyGA | Ranum Lab, U of Florida | In-House |
| Mouse IgG1 HB9 | Developmental Studies Hybridoma Bank (DSHB) | Cat#81.5C10 |
| Mouse IgG2b Islet1/2 | Developmental Studies Hybridoma Bank (DSHB) | Cat#39.4D5 |
| Goat polyclonal anti-ChAT | Sigma AB144P | Cat#AB144P |
| Mouse monoclonal anti-TUJ1 | Biolegend | Cat#801201 |
| Mouse monoclonal anti-C9ORF72 | GeneTex | Cat#GTX632041 |
| Rabbit monoclonal anti-Histone H3 | Cell Signaling Technology | Cat#4499 |
| Rabbit anti-H3K4me3 | Cell Signaling Technology | Cat#9751 |
| Rabbit monoclonal anti-H3K27me3 | Cell Signaling Technology | Cat#9733 |
| Rabbit monoclonal anti-H3K27ac | Cell Signaling Technology | Cat#8173 |
| Rabbit anti-IgG | Cell Signaling Technology | Cat#66362 |
| **Chemicals** |  |  |
| PARP inhibitor | CaymanChemicalCompany | CAS#763111-49-5 |
| MutSβ inhibitor | AmBeed | CAS#1354950-90-5 |
| **Critical Commercial Assays** |  |  |
| EZ DNA Methylation-Gold Kit | Zymo Research | Cat#D5006 |
| PyroMark Q48 Advanced Reagents | Qiagen | Cat#974002 |
| PyroMark Q48 Magnetic Beads | Qiagen | Cat#974203 |
| PyroMark PCR Kit | Qiagen | Cat#978703 |
| DNeasy Blood & Tissue Kit | Qiagen | Cat#69504 |
| QIAamp DNA Micro Kit | Qiagen | Cat#56304 |
| Zymoclean Gel DNA Recovery Kit | Zymo Research | Cat#D4002 |
| DNA Clean & Concentrator-5 | Zymo Research | Cat#D4013 |
| X-tremeGENE™ 9 DNA Transfection Reagent | Sigma Aldrich | Cat#6365809001 |
| Direct-zol RNA Miniprep | Zymo Research | Cat#R2050 |
| Nanobind PanDNA HMW Extraction Kit | PacBio | Cat#103-260-000 |
| Nanobind CBBDNA HMW Extraction Kit | PacBio | Cat#102-301-900 |
| Fast SYBR Green Master Mix | Life Technologies | Cat#4385618 |
| Illumina DNA Prep | Illumina | Cat#20060060 |
| SMRTbell® Express Template Prep Kit 2.0 | PacBio | Cat#100-938-900 |
| Pico Methyl-Seq Library Prep Kit | Zymo Research | Cat#D5455 |
| CUT&RUN Assay Kit | Cell Signaling Technology | Cat#86652 |
| Qubit 1X dsDNA HS Assay Kit | Thermo Scientific | Cat#Q33231 |
| NEBNext® Ultra™ II DNA Library Prep Kit for Illumina | New England Biosciences | Cat#E7645 |
| **Deposited Data** |  |  |
| Raw data files for DNA sequencing | NCBI Gene Expression Omnibus | Database: Being deposited and available upon reviewer’s request if needed. |
| Raw data files for RNA-seq | NCBI Gene Expression Omnibus | Database: Being deposited and available upon reviewer’s request if needed. |
| **Experimental Models: Organisms/Strains** |  |  |
| R26-dCas9-Dnmt3a-P2A-GFP | This Paper | N/A |
| FVB/NJ-Tg(C9orf72)500Lpwr/J | The Jackson Laboratory | Stock No: 029099 |
| Note: All the animal related experiments were in compliance with the institutional guidelines and approved by the Committee on Animal Care (IUACAC) and Institute of Comparative Medicine (ICM) of Columbia University. |  |  |
| **Experimental Models: Cell Lines** |  |  |
| CS52iALS-C9nxx | Cedars-Sinai Biomanufacturing Center |  |
| CS52iALS-C9n6.ISOxx | Cedars-Sinai Biomanufacturing Center |  |
| **Recombinant DNA** |  |  |
| dCas9-Dnmt | This paper | N/A |
| pgRNA | This paper | N/A |
| See “Plasmid design and construction” in METHOD DETAILS section |  |  |
| **Sequence-Based Reagents** |  |  |
| See Supplemental Table for primer sequences | This paper | N/A |
| **Software and Algorithms** |  |  |
| MACS (ChIP-seq algorithms) | Wu et al., 2014b | http://liulab.dfci.harvard.edu/MACS/ |
| ImageJ (Fiji) | NIH | http://imagej.net/Fiji |
| CellProfiler4.2.6 | Stirling et al., 2021 | https://cellprofiler.org/ |
| Prism 10 | GraphPad Software |  |
| QuantStudio 3 | LifeTechnology |  |
| Epi2ME Workflow | Oxford Nanopore Technologies Plc | https://github.com/epi2me-labs |
| Minimap2 | Li, H. (2018) | https://github.com/lh3/minimap2 |
| TRGT | PacBio | https://github.com/PacificBiosciences/trgt |

### CONTACT FOR REAGENT AND RESOURCE SHARING

Further information and requests for reagents may be directed to, and will be fulfilled by the corresponding author X. Shawn Liu

### METHOD DETAILS

#### Plasmid design and construction

PCR amplified TRE promoter from 138-dCas9-Dnmt3a (Addgene plasmid: 84570) and tagGFP (synthesized gene block from IDT) were cloned into a FUW vector (Addgene plasmid: 14882) via Gibson Assembly (NEB) as a modified FUW lentiviral vector construct. The sgRNA expression plasmids were cloned by inserting annealed oligos into a modified pgRNA plasmid (Addgene plasmid: 44248) with AarI site as a modified lentiviral vector construct. A T2A-iRFP670 cassette was inserted downstream of the puromycin resistance gene in pLKO.1-Scrambled (Addgene plasmid: 136035). Lentiviral shRNA constructs targeting MSH2 were subsequently generated by replacing the scrambled shRNA sequence with an MSH2-targeting oligonucleotide described previously^58^. For in vivo experiments, sgRNAs were cloned into the modified AAV construct^35^ using a SapI cut site. Oligonucleotides were ordered from Integrated DNA Technologies (IDT). All constructs were sequenced before transfection. Primer information for sgRNA design and construction is listed in Supplemental Table.

#### Viral production

Lentiviruses expressing dCas9-DNMT3A-P2A-GFP, dCas9-dead DNMT3A-P2A-GFP, dCas9-P2A-BFP, MSH2-shRNA, Scrm-shRNA, rtTA and sgRNAs were produced by transfecting HEK293T cells with FUW constructs or sgRNA constructs alongside standard packaging vectors (pCMV-dR8.74 and pCMV-VSVG) using X-tremeGENE 9 (Sigma Aldrich). Collected lentiviral supernatant were concentrated via ultra-centrifugation at 23,000 rpm, 4°C for 1 hour and 45 minutes and resuspended in PBS. The aliquoted lentivirus is stored in −80 for usage.

For AAV packaging, approximately 15 million AAV-293 cells were seeded per 15 cm^2^ dish. When the cells were ∼90% confluent, they were transfected with 317.35 ug of transfer plasmid, 317.35 ug of AAV9 (Addgene #112865), and 634.5 ug of pAdDeltaF6, 60 mL Jetprime buffer, and 10.2 mL Jetprime transfection reagent after a full media change. Then, cells were scraped off and collected with the supernatant and centrifuged at 1500 rpm for 5 minutes to pellet the cells. The supernatant was transferred to a new bottle with 25% final concentration of PEG 8000 (Polyethylene glycol) (bioWORLD) and stored at 4°C overnight to precipitate the AAV. The cell pellet was resuspended in 4 mL of Salt Activated Nuclease (SAN) (4ul/mL, Sigma Aldrich) + SAN digestion buffer (29.22 g of NaCl + 4.85 g of Tris Base + 2.03 g MgCl2•6H2O to a 1 L bottle of Molecular Water) and incubated in a 37°C water bath for 1 hour and subsequently stored at 4°C. PEG precipitated solution was centrifuged at 3900 rpm for 30 minutes to pellet the AAV. The pelleted was resuspended with 1 mL SAN + SAN digestion buffer and added into the lysed cell pellet solution. The AAV solution was then incubated in a 37°C water bath for 1 hour followed by a final spin at 2000 rpm to remove any residual cell debris. AAV lysate was added to an iodixanol gradient containing a 15%, 25%, 40%, and 60% layer and ultracentrifuged in a Beckman Coulter Optima L-90K Ultracentrifuge at 69,000 rpm for 1 hour. Following ultracentrifugation, a needle and syringe were used to remove the AAV lysate in the 40% layer. To further concentrate and clarify the AAV, the product from the iodixanol gradient was run through a Vivaspin 20 (Sartorius) with the addition of 40mL Ringer’s Solution, lactate-buffered (Thermo Scientific) at max speed at 5–10 minutes intervals until a final volume between 0.5-1mL was achieved. AAV was then stored in the 4°C for up to 3 months or in the −80°C for up to a year. Vectors were titrated by qPCR following the instruction by Takara.

#### iPSC culture and lentiviral transduction

Human iPSCs were cultured on GFR Matrigel (Corning, #356231) in mTeSR Plus media (Stemcell Technologies, # 100-0276). Upon lentiviral transduction, FACS (Fluorescence-Activated Cell Sorting) selection was conducted to obtain a homogenous population of transduced cells. In brief, infected cells were briefly treated with doxycycline (1 ug/mL) to induce expression of dCas9-Dnmt3a or dCas9-dead-Dnmt3a. Following dissociation with Accutase (Gibco A11105) into single-cell suspensions in growth medium, the cells were sorted for double GFP, mCherry positivity with Sony MA900 according to the manufacturer’s protocol at Columbia Stem Cell Initiative Flow Cytometry Core. Sorted cells were plated back onto GFR Matrigel-coated plates for expansion. Cells were cultured in the presence of doxycycline and the indicated inhibitor at the concentrations listed: PARP inhibitor (5 μM final concentration, CaymanChemicalCompany, 763111-49-5), MutSβ inhibitor (15 μM final concentration, AmBeed, 1354950-90-5).

#### iPSC differentiation into motor neurons

iPSC embryoid body-based differentiation was performed using an optimized protocol from Columbia Stem Cell Initiative Stem Cell Core. hiPSCs were dissociated with ReLeSR (Stemcell Technologies, 05872) for 2 – 5 mins at 37 °C and resuspended in differentiation medium N2B27 [[Advanced DMEM F12, Neurobasal (Life Technologies)], supplemented with N2 (Life Technologies), B27 without Vitamin A (Life Technologies), penicillin/streptomycin 1%, β-mercaptoethanol 0.1% (Life Technologies), glutamine 1% (Life Technologies), Y-27632 (10 μM, Stem Cell Technologies), CHIR-99021 (3 µM), SB431542 (20 μM) and LDN-193189 (0.1 μM,), bFGF (10 ng/mL) and ascorbic acid (10 μM). Cells were then seeded in ultra-low attachment 6-well plates (Corning, 3571) to form embryoid bodies. Media was changed at indicated timepoints with various combinations of patterning molecules (Fig S6A). At Day 16, embryoid bodies were dissociated in 0.25% Trypsin-EDTA (Thermo Scientific, 25200114) supplemented with DNase I (50 μg/ml), counted and replated on well plates coated with poly-L-ornithine (20 μg/mL, Sigma-Aldrich #P4957) and laminin (3 μg/mL, Life Technologies 23017-015). Either dCas9-Dnmt3a or dCas9-dead Dnmt3a with sgRNA are introduced to C9 motor neurons on Day 5 after EB dissociation by lentiviral transduction and induced for expression by Dox treatment.

#### Mouse lines, breeding strategies, and AAV injections

LSL-dCas9-Dnmt3a (dCas-DNMT3A) mouse lines were generated by blastocyst injection of the genetically engineered KV-1 hybrid mouse embryonic stem cells (mESC), embryo transplantation, chimeric mouse production, and germline transmission by crossing with C57BL/6 mouse line in Genetically Modified Mouse Models/GMMMSR (HICCC) core facility at Columbia University Irving Medical Center. The targeted KV-1 mESC clones were generated by electroporation of the modified Rosa26 targeting vector construct Ai9 (Addgene 22799) containing LSL-dCas9-Dnmt3a cassette and identification of positive clones by genotyping PCR. Detailed characterization of this mouse line was described previously^35^. FVB/NJ-Tg(C9orf72)500Lpwr/J (C9-FVB) mice were imported from Jackson Laboratories, these mice carry a bacterial artificial chromosome containing a copy of the human C9orf72 gene with an approx. 500 repeat expansion. C9-FVB hemizygote mice were crossed with dCas-Dnmt3a homozygous mice to produce offspring heterozygous for the dCas-Dnmt3a and either hemizygous or wild type for the C9-BAC. P3-P5 offspring were anesthetized on ice and injected bilaterally with AAVs as described below and allowed to ages. Between P90-P93, offspring brains were harvested for experimental analysis. Mice were handled in accordance with institutional guidelines and approved by the Institutional Animal Care and Use Committee (IUCAC) and Institute of Comparative Medicine (ICM) of Columbia University.

#### RNA isolation and RT-qPCR

Cells were lysed in Trizol (Thermo Scientific, 15596026) and put through Direct-zol RNA purification kit in accordance to manufacturer’s instructions and cDNA was synthesized using Hiscript III RT Supermix (Vazyme, R323-01). Quantitative PCR was prepared with FAST SYBR Green Master Mix (Thermo Scientific, 4385612) and performed in QuantStudio 3 (Life Technology). Primer information for C9orf72 variant specific RT-qPCR is listed in Supplemental Table.

#### RNA-sequencing for iPSCs and induced motor neurons

Library preparation and sequencing were performed in Novogene using extracted RNA from cells. generate 30M raw reads for each sample. Read quality was assessed using FastQC, and then adaptor sequences and low-quality reads were trimmed using Trim Galore. Trimmed reads were aligned to hg38 using STAR^59^ with default settings. Differentially expressed genes were determined using DESeq2 with cut offs of p-adjusted value < 0.05 and a fold change greater than 1.5. RNA-sequencing data was visualized as scatterplot of the Log2 counts per million (CPM) or fragments per kilobase million (FPKM) between scrambled sgRNA samples and targeting sgRNA samples. 0.1 was added to each gene count to prevent log transforming a value of 0.

#### RNA FISH

Coverslips coated in iPSCs or induced motor neurons were washed with 1x PBS, then fixed in 4% paraformaldehyde for 20 minutes. Coverslips were then washed three times in PBS and permeabilized overnight in 70% ethanol at 4°C. When RNAse control was required, coverslips were with incubated in 100 µg/mL RNase diluted in 2X SSC at 55°C for 30 min. Coverslips were then incubated in 40% formamide in 2x SSC for 10min. followed by hybridization with a fluorophore-conjugated oligo probe for 2hrs at 55°C. The hybridization probe solution was prepared by diluting .016ng/ul 5’ Alexa 646-4x C4G2 probe (IDT) in hybridization buffer as follows: 40% formamide, 10% dextran sulfate, 1 mg/mL Yeast transfer RNA, 1 mg/mL Salmon sperm DNA, 2X SSC. Following hybridization, cells were washed in 40% formamide in 1x SCC for 30min at 55°C. Next 2 washes with 1x SCC were performed. In the final wash, DAPI was included at a 1:5000 dilution. Coverslips were then mounted using ProLong Diamond Antifade medium (Invitrogen) before imaging.

For mouse tissue, cryopreserved sections mounted to slides were fixed in 4% paraformaldehyde for 20 minutes and permeabilized in 70% ethanol at 4°C for 1 hours or longer. Tissue was rehydrated in 40% formamide/2x SSC for 10mins. Next, sections were blocked in hybridization solution without probe (40% formamide, 10% dextran sulfate, 0.25mg/ml yeast transfer RNA, 2mM vanadyl sulfate ribonucleosides in 2x SSC) at 55°C for 30min. 5’ Alexa Fluor 646-4x C4G2 probe was denatured at 95°C for 2min and cooled on ice to prevent reconfirmation. Probe was diluted to 0.2ng/ul in hybridization solution as previously described. Sections were incubated in hybridization with probe for 3hrs at 55°C. Following hybridization, slides were washed 3 times in 40% formamide in 2x SSC, then briefly in PBS. Slides were washed for 10 minutes in 0.25% Sudan Black, flushed with running distilled H2O, and washed in 1x PBS containing 1:5000 DAPI. Slides were coverslipped with ProLong Diamond Antifade medium (Invitrogen).

#### DNA FISH

Cells were fixed in 2% paraformaldehyde for 15min. then washed with 1x PBS and permeabilized with pre-chilled0.4% Triton X-100 in 1x PBS for 10 min. on ice. Cells were treated with 0.1 ug/ul RNase A at 37°C for 1 hour then washed in 1x PBS and permeabilized again in pre-chilled 0.7% Triton X-100 in 0.1M HCl for 10 min. on ice. A hybridization solution containing 50% formamide, 2x SSC, 10% dextran sulfate, and 1uM probe (4x-C4G2 with a 3’ Alexa Fluor 488 tag; IDT) was prepared. Coverslips were denatured in hybridization solution at 95°C for 30mins, then incubated at 37°C overnight. Cells were then washed in 0.4x SSC containing 0.3% Tween-20 for 10min then washed in PBS. Cells were washed an additional time in PBS followed by a final 10min wash in PBS containing 1:5000 DAPI. Coverslips were slide mounted with ProLong Diamond Antifade medium (Invitrogen).

#### DPR immunoassay

Briefly, motor neurons were lysed in RIPA buffer with 2% SDS and protease inhibitors (Roche complete mini EDTA-free) and then sonicated using Qsonica Sonicator Q55 (Qsonica). Lysates were centrifuged at 17,000 g at 16°*C* to remove insoluble material, and supernatant was collected in fresh tubes. The protein concentration of lysates was determined using Qubit protein assay (Thermo Fisher Scientific) following manufacturer’s instructions.

Meso Scale Discovery (MSD) immunoassay was performed in singleplex using 96-well SECTOR plates (MSD, Rockville, Maryland) to quantify poly(GA) expression levels. The assay was performed as previously described^60,61^. 45 µg of protein was loaded per well in duplicate. Unlabelled anti-poly(GA) antibody (Sigma Aldrich, #MABN889) was used as capture, and a biotinylated anti-poly(GA) (GA 5F2, kindly gifted by Prof Dieter Edbauer) was used as detector.

#### Immunofluorescence staining

For immunofluorescence staining of induced motor neurons 2 x 10^5^ induced motor neurons were seeded onto poly-ornithine and laminin coated coverslips in 24-well plates and fixed in 4% PFA for 20 minutes at room temperature. Fixed cells were washed twice in PBS+, and permeabilized/blocked in 0.2% Triton-X 100,0.1% Tween-20, 1.5% donkey serum in PBS+ for 30 minutes, room temperature. Following 3 washes in PBS+, primary antibodies were diluted in PBS+ with 0.2% Triton-X and incubated at 4’C, overnight. The coverslips were washed 3 times with PBS+ and incubated with secondary antibodies for 1 hour at room temperature. Another 3 PBS+ washes were done, and DAPI was added during the 2^nd^ wash step before being mounted with ProLong Diamond Antifade medium (Invitrogen). The following antibodies were used: mouse IgG1 HB9 (1:100), mouse IgG2b Islet1/2 (1:100), ChAT (1:500), TUJ1 (1:500). Images were acquired on Nikon Eclipse Ts2R using 20x objective, and were processed using FIJI/ImageJ.

For mCherry/NeuN co-localization assay in mice, slide-mounted cryopreserved sections were thawed on the bench for 10min, fixed in 4% paraformaldehyde for 15min, and washed 3 times in 1x PBS. Slides were then blocked and permeabilized for 1 hour in 1X PBS with 0.3% Triton X-100 and 3% normal donkey serum. Sections were then washed three times in PBS and incubated with primary antibodies (rabbit anti-mCherry, 1:500; guinea pig anti-NeuN,1:1500) diluted in 1X PBS with 0.3% Triton X-100 and 1% normal donkey serum overnight at 4°C. Slides were then washed three times in PBS and incubated in fluorescence-conjugated, species-specific secondary antibodies diluted 1:500 in 1X PBS with 0.3% Triton X-100 and 1% normal donkey serum for 1 hour at room temperature. Slides were then washed 3x in PBS before a final 10min wash with PBS containing DAPI diluted 1:5000. Slides were then coverslipped with ProLong Diamond Antifade medium (Invitrogen).

For polyGA/NeuN staining in mice slide-mounted cryopreserved sections were thawed on the bench for 30 min, fixed in 4% paraformaldehyde for 15min and washed 3 times in 1x PBS. Slides were permeabilized with 0.5% Triton X-100/PBS for 15’ at RT, blocked for 1 hour with background sniper + 2% normal goat serum. Sections were then incubated with primary antibodies (rabbit anti-GA, 1:1000 and mouse anti-NeuN,1:300) diluted in 1X PBS with 10% background sniper + 2% normal goat serum overnight at 4°C. Slides were then washed three times in PBS-Triton 0.1% and incubated in fluorescence-conjugated, species-specific secondary antibodies diluted 1:500 in 1X PBS and 1% normal goat serum and incubated at room temperature for 1h. Slides were then washed 3x in PBS-Triton 0.1% before a final 15 min incubation with Sudan Black and 3min incubation with PBS containing DAPI diluted 1:5000. Slides were then mounted with DAKO.

#### Imaging and image processing for DNA and RNA FISH and *in vivo* experiments

Images were acquired on a Nikon Yokogawa Spinning Disk Field Scanning Confocal at the Confocal and Microscopy Core at the Herbert Irving Comprehensive Cancer Center at Columbia University. For all *in vitro* RNA and DNA FISH experiments in both fixed cells and tissue and for all *in vivo* experiments, images were acquired using a 60x oil objective lens. Images were processed using ImageJ/FIJI and/or Adobe Photoshop. For *in vitro* experiments, quantification was carried out on 12 representative images unless otherwise specified. For *in vivo* experiments on RNA foci, quantification was carried out on 35 representative images from across the cortex. Foci quantification was carried out using a CellProfiler. For *in vivo* experiments on polyGA, quantification was performed via manual quantification on all cells in a 10um thick slice of retrosplenial cortex as specified in figure legend. Statistical analysis and data plotting as mean ± SEM were carried out in GraphPad Prism.

#### Multi-electrode array recording

5 x 10^5^ dissociated EBs were seeded into poly-ornithine and laminin coated MaxTwo 6-well plates (#MX2-S-6W) directly and kept in supplemented Neurobasal media (Gibco, 21103049) or BrainPhys Nueronal Cultural Media (Stem Cell Technologies, 05790). Recordings of spontaneous activity during 20 minute periods were performed over a course of 1 month. Biological triplicates for each type of motor neurons were included.

#### Protein extraction and western blot

Cells were lysed using RIPA buffer supplemented with protease and phosphatase inhibitor cocktail (Thermo Scientific, #78442) and subjected to standard immunoblotting analyses. Mouse anti-Cas9 (1:1000), Rabbit anti-GAPDH (1:1000), Mouse anti-C9orf72 (1:500), Rabbit anti-Histone H3 (1:1000) antibodies were used.

#### Pyro-sequencing

Genomic DNA was extracted using DNeasy Blood & Tissue Kit and subjected to bisulfite conversion using EZ DNA Methylation Gold following manufacturer’s instructions. Bisulfite-converted DNA was amplified with Pyromark PCR kit and resulting amplicons were pyrosequenced using PyroMark Q48 Autoprep according to manufacturer’s instructions. Pyro-sequencing primer sequences are listed in Supplemental Table.

#### Long-read sequencing for repeat sizing and methylation analysis

##### Whole genome sequencing (WGS)

High-molecular weight gDNA (HMW gDNA) was extracted from 1 x 10^6^ hiPSCs using the PacBio Nanobind CBB kit. DNA size quality control was assayed via Agilent Femto Pulse (Agilent Technologies, Inc., M5330AA). For PacBio platform, SMRTbell libraries were prepared using SMRTbell® Express Template Prep Kit 2.0 and sequenced on Revio system by Genomics Resources Core Facility at Weill Cornell Medicine. HiFi reads were aligned using pbmm2 to hg38 reference genome. Tandem Repeat Genotyping Tool (TRGT) was used to profile repeat length, composition and methylation and visualized using TRVZ ^62^. For Nanopore platform, libraries were prepared using (Oxford Nanopore Technologies, SQK-LSK114) for simplexing experiment, and sequenced on MinION R10.4.1 flow cell using the MK1B sequencer according to manufacturer’s instructions.

##### Targeted sequencing (PureTarget)

HMW gDNA was extracted from 1 x 10^6^ hiPSCs or approximately 10mg of mouse brain tissue using Nanobind PanDNA kit and similarly analysed for size quality control. 1 – 2 ug HMW gDNA was used per experimental group to construct PureTarget repeat expansion panel libraries (PacBio, 103-390-400.) according to manufacturer’s instructions and sequenced on Revio system at Genomics Resources Core Facility at Weill Cornell Medicine. Data analysis was performed in both SMRT Link using PureTarget repeat expansion analysis workflow and at command line. Both TRGT and TRVZ was used for sequence analysis and visualization respectively.

##### Cas9-based enrichment library preparation for the C9orf72 locus

The library preparation was performed as described in Gilpatrick *et al.*^63^ with minor modifications. Briefly, high molecular genomic DNA were dephosphorylated with Quick CIP enzyme (New England Biolabs, catalog #M0508). In parallel, Cas9 ribonucleaoprotein complex (RNP) were formed by pooling Cas9 (HiFi Cas9 Nuclease V3 IDT, Catalog #1081060) and sgRNAs (see the table below) targeting flanking region of human C9orf72 GGGGCC repeat synthesized by Integrated DNA Technologies (IDT). The dephosphorylated gDNA was cleaved by Cas9 by incubating with pre-assembled Cas9 RNPs, followed by dA-tailing using non-templated dATP (Zymo Research, Catalog #D1005) and Taq polymerase (New England Biolabs Catallabs, Catalog #M0273L). Sequencing libraries were prepared using (Oxford Nanopore Technologies, SQK-LSK114) for simplexing experiment, or Native Barcoding Kit 24 V14 (Oxford Nanopore Technologies, SQK-NBD114.24) for multiplexing experiments, following manufacturer’s instructions.

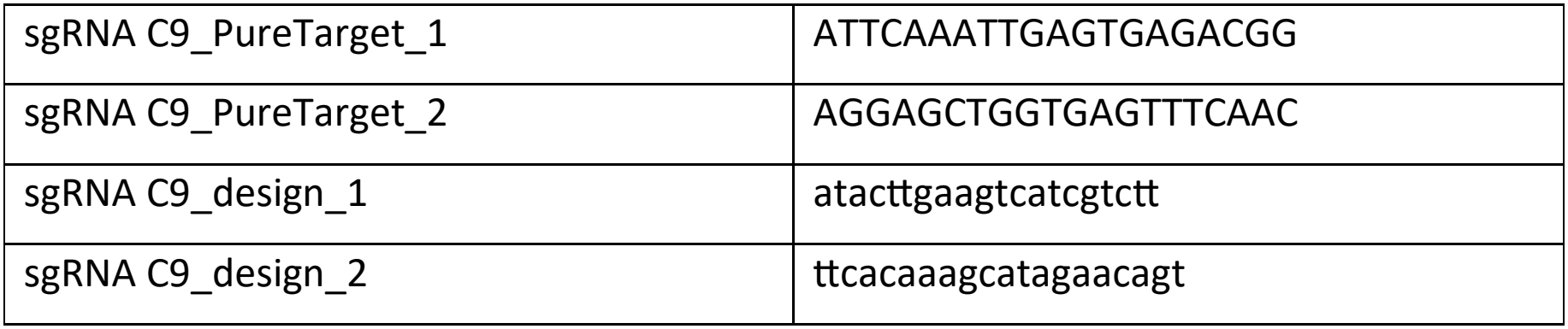

##### Nanopore sequencing and analysis

The libraries were sequenced on a MinION R10.4.1 flow cell using the MK1B sequencer according to manufacturer’s instruction. Sequencing runs were operated using the MinKNOW software. The sequencing time was 24 hrs. Raw data (POD5 files) were processed using MinKnow software or Epi2ME Workflow pipeline^64^. Base calling and DNA methylation calling were performed using Dorado employing the super-accuracy (SUP) model. The reads were aligned to the hg38 genome using Minimap2^65^ with recommended parameter for ONT long reads (-ax map_ont). TRGT^66^ was used to profile and visualize repeat length, composition and methylation.

#### ChIP assay and analysis

10 million cells per group were cross-linked by 1% formaldehyde in the medium for 10 min in room temperature, and then quenched by adding 0.125 M Glycine for 5 minutes. Collected cells were washed with PBS twice, and then re-suspended in 1 ml of sonication buffer. Sonication was performed at peak power 75 W, duty factor 10%, average power 7.5 W for 20 minutes on chilled water. Cell lysates were spun down at 20,000 x rpm for 10 min at 4 °C. 50 ul of supernatant was saved as input. 10 ul of anti-Cas9 antibody was added and incubate overnight at 4 °C. 50 ul protein G dynabeads was added into antibody-cell lysate mixture and incubated overnight at 4 °C. The beads were then washed sequentially with sonication buffer, sonication buffer containing high salt (500 mM NaCl), LiCl wash buffer, and TE buffer. Bound protein-DNA complexes were eluted from beads by incubating at 65°C for 15 minutes following reverse cross-linking at 65°C overnight. The bound DNA was recovered through phenol/chloroform precipitation and subjected to qPCR analysis and sequencing. Primer information can be found in Supplemental Table.

Sequencing data was analyzed with a previously reported method ^67^ with modifications. In brief, adaptor sequences and low-quality reads were removed using Trim Galore. The remaining reads were mapped to hg19 reference genome using Bowtie2 with default parameters^68^. Sequencing reads were normalized across samples and peaks were called by MACS2^69^. To identify binding sites for dCas9-Dnmt3a, samples with dCas9-Dnmt3a alone, dCas9-Dnmt3a with scrambled sgRNA, and the mock sample were used as controls to call peaks. Peaks unique in the dCas9-Dnmt3a with target sgRNAs sample were then designated as candidate binding sites. Peaks were annotated to their nearest gene with the ChIPSeeker package^70^.

#### Whole Genome Bisulfite Sequencing and analysis

Genomic DNA was extracted from C9-ALS iPSC edited by dCas9-Dnmt3a (dC-D) or dCas9-dead Dnmt3a (dC-dD) with G4C2 target sgRNA, and then subjected to sequencing library preparation according to instructions in Pico Methyl-Seq Library Prep Kit. Paired-end Illumina sequencing was performed by Novogene. Adaptor sequences and low-quality reads were removed by Trim Galore and remaining high-quality reads were mapped to the hg19 reference genome by Bismark with the parameters “— non_directional –local --un --ambiguous –hisat2 -N 1 -p 2 -score_min L, −6, −0.3.” The differentially methylated CpGs (DMC) were called by methylkit^71^. DMCs were filtered according to the following criteria: each CpG site had a read coverage of at least 1, q value < 0.01 (adjusted P value for the False Discovery Rate), and a difference in DNA methylation percentage larger than 20%. Based on the DMCs, differentially methylated regions (DMR) were determined by identifying regions that included at least 3 DMCs with a methylation change in the same direction and a distance between the DMCs being less than 250 bp. The genes annotated in the differentially methylated regions were defined as differentially methylated genes (DMG).

#### Amplicon Sequencing for methylation analysis

NeuN+ nuclei from one hemisphere of the mouse brain were isolated and sorted into mCherry positive and negative groups via FACS. Gating channels were as follows: DAPI-488 for doublet exclusion, a NeuN 488 fluorophore-tagged antibody for NeuN gating, and mCherry-594 excitation for mCherry gating. Genomic DNA was isolated using the Qiagen DNA Easy Blood and Tissue kit. DNA was bisulfite converted using the Zymo EZ DNA Methylation Gold Kit and the C9orf72 CGI-1 and CGI-2 were PCR amplified. Amplicons were sequenced by Plasmidsaurus. Sequencing reads were aligned to the hg38 reference genome using bismark with the parameters “—mm2 –non_directional”. CpG methylation status was extracted using bismark_methylation_extractor. Only CpGs covered by at least 100 reads will be used for further analysis.

#### Analysis of Target ALS Data Engine for human C9orf72 methylation assessment

The Target ALS Foundation’s HiFi LR Sequencing Collection utilizes HiFi long read sequencing to identify structural variants and repeat expansions in patient samples. Their Tandem Repeat dataset includes methylation data across repetitive structural motifs. We limited our search to the C9orf72 (GGCCCC)n motif. We then refined the (GGCCCC)n motif dataset to individuals also present in the Postmortem Tissue Core’s NYGC Whole Genome Sequencing (WGS,) Clinical Data, and Sequencing Data datasets, which included information on the subjects C9orf72 repeat expansion status at death among other metrics. None of the individuals present in this dataset were also present in the Natural History Study, confirming that HiFi LR Sequencing motif data was assessed from postmortem brain tissue. We focused on individuals with cerebellar tissues. From this, we identified 39 subjects positive for the G4C2 repeat expansion at death and 48 negative for the expansion at death as identified in the Clinical Data. In these samples, we observed the average methylation across the (GGCCCC)n motifs broken up by allele and C9 G4C2 repeat expansion carrier status. For some of the negative samples, only one repeat size and corresponding average methylation ratio was identified, thus there was no “long” and “short” allele. These samples were then only represented the “short” allele group. Finally we observed the samples and as a correlation of average methylation to log-transformed repeat length of all C9orf72 (GGCCCC)n regardless of group.

### DATA AND SOFTWARE AVAILABILITY

Raw data files for DNA sequencing and RNA sequencing are being deposited in the NCBI Gene Expression Omnibus. Available upon reviewer’s request if needed.

## Supplemental Figure and Legends

See figure section.

---

**Supplementary Figure S1.**
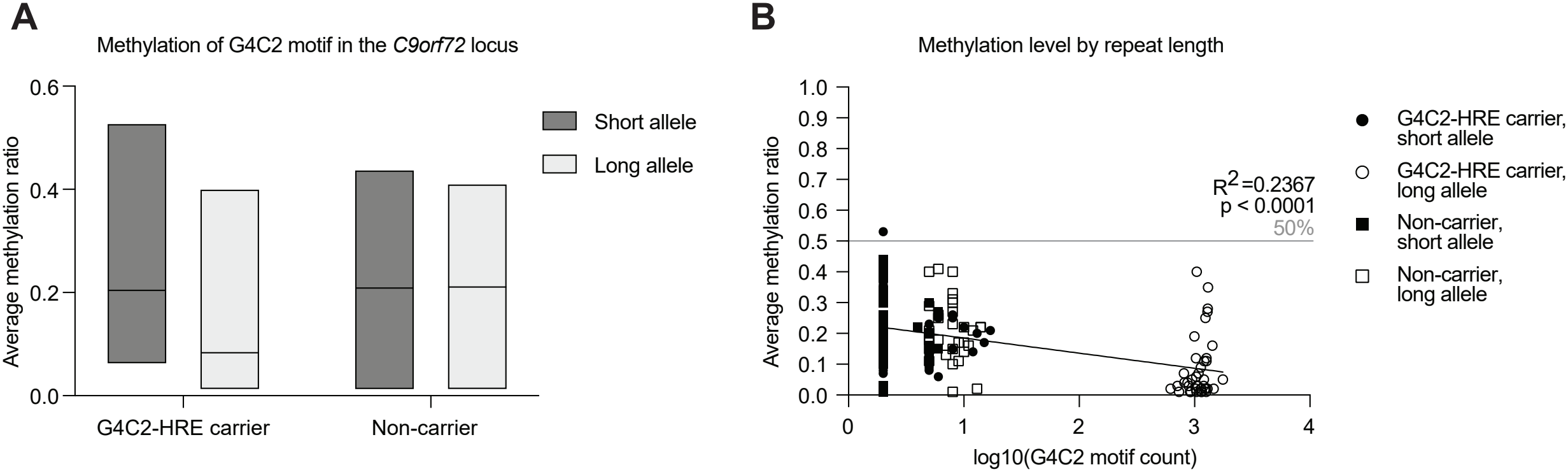
Methylation analysis of human postmortem cerebellar tissues from the Target ALS database. A. Average methylation of the (G4C2)n repeats in *C9orf72* locus. (G4C2)_2-17_ for the short alleles of G4C2 hexanucleotide repeat expansion (G4C2-HRE) carriers, N=39; (G4C2)_620-1762_ for the long alleles of G4C2-HRE carriers, N=39; (G4C2)_2-6_ for the short alleles of non-carriers, N=48; (G4C2)_5-14_ for the longer alleles of non-carriers, N=32. The line within each box represents the mean of methylation level. B. Correlation of methylation ratio and log10 of the G4C2 motif number count divided for visualization by short and long alleles and by G4C2-HRE carrier status. Simple linear regression of all data points (N=158).

**Supplementary Figure S2.**
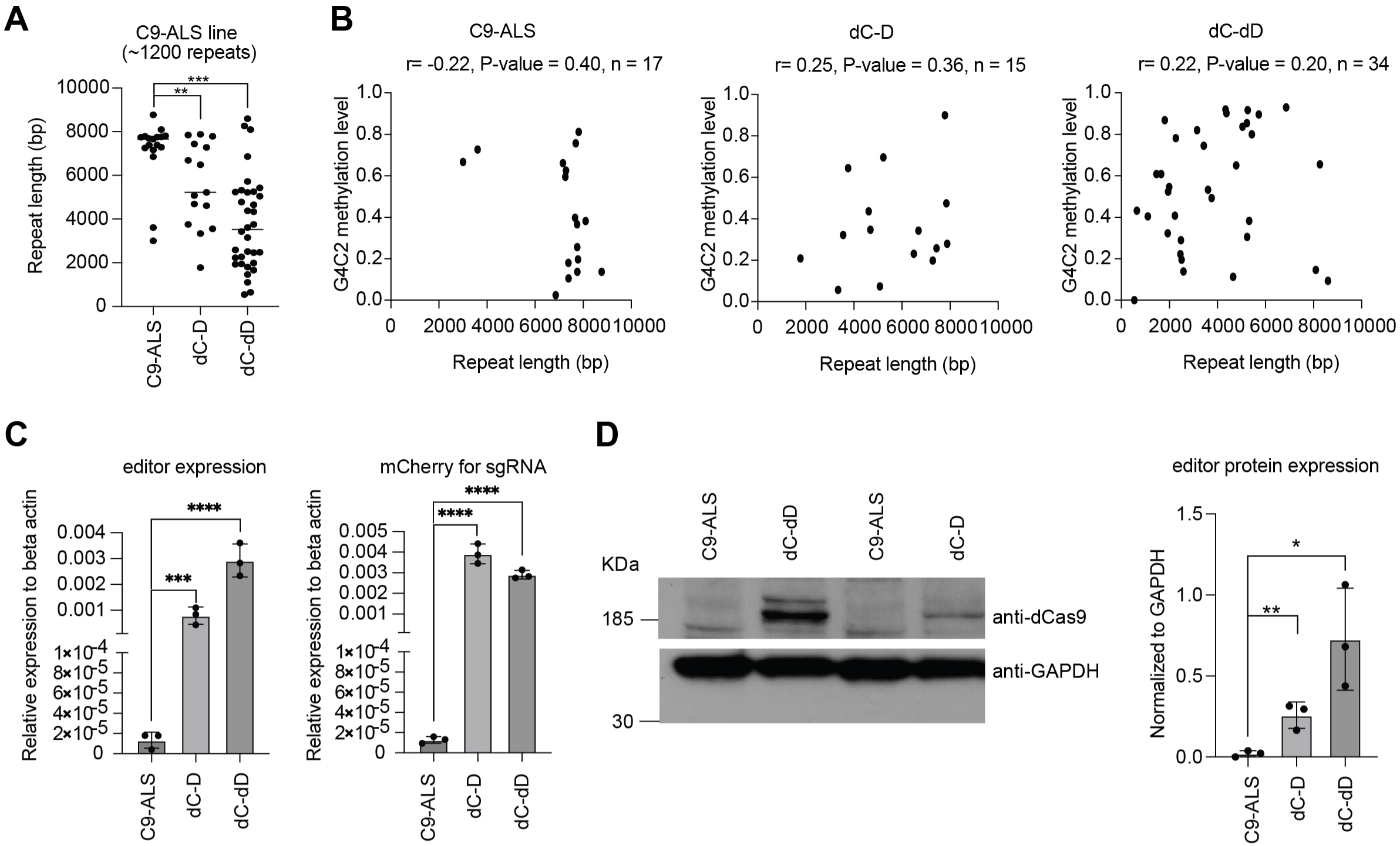
Editing G4C2 repeats by dCas9-Dnmt3a/dead Dnmt3a in another C9-ALS line. A. Long-read sequencing analysis of G4C2 repeat length (bp) in unedited C9-ALS iPSC with 1000-1200 repeats, edited by dCas9-Dnmt3a (dC-D), or dCas9 fused with a catalytically dead Dnmt3a (dC-dD), with a G4C2 target sgRNA (N= 15-34 long reads per group, each dot represents an individual full-length read; horizontal lines represent the mean. **P<0.01, ***P < 0.001, Mann-Whitney U test with Holm correction). B. Correlation between G4C2 repeat length (bp) and G4C2 methylation level in cells described in A. Spearman rank correlation is denoted as r alongside P-value is as follows: C9-ALS: r=-0.22, P-value =0.4, N=17; dC-D: r=0.25, P-value=0.36, N=15; dC-dD r=0.22, P-value =0.2, N=34. C. qPCR analysis of editor expression and mCherry expression for sgRNA in unedited C9-ALS iPSC, edited by dC-D or by dC-dD, with a G4C2 target sgRNA (n=3; shown is the mean relative expression ± SD of biological replicates. ***P<0.001, ****P<0.0001, One-way ANOVA with Dunnett’s post-hoc analysis). D. Immunoblot of editor (∼190 kDa) and GAPDH (37 kDa; loading control) in C9-ALS iPSCs edited with dC-D or dC-dD, each relative to unedited line. Band intensities were quantified by densitometry using ImageJ, normalized to GAPDH within each lane and expressed relative to the unedited control (n=3; shown is mean value ± SD of biological replicates, *P=0.0179, **P=0.0078, One-way ANOVA with Dunnett’s post-hoc analysis)

**Supplementary Figure S3.**
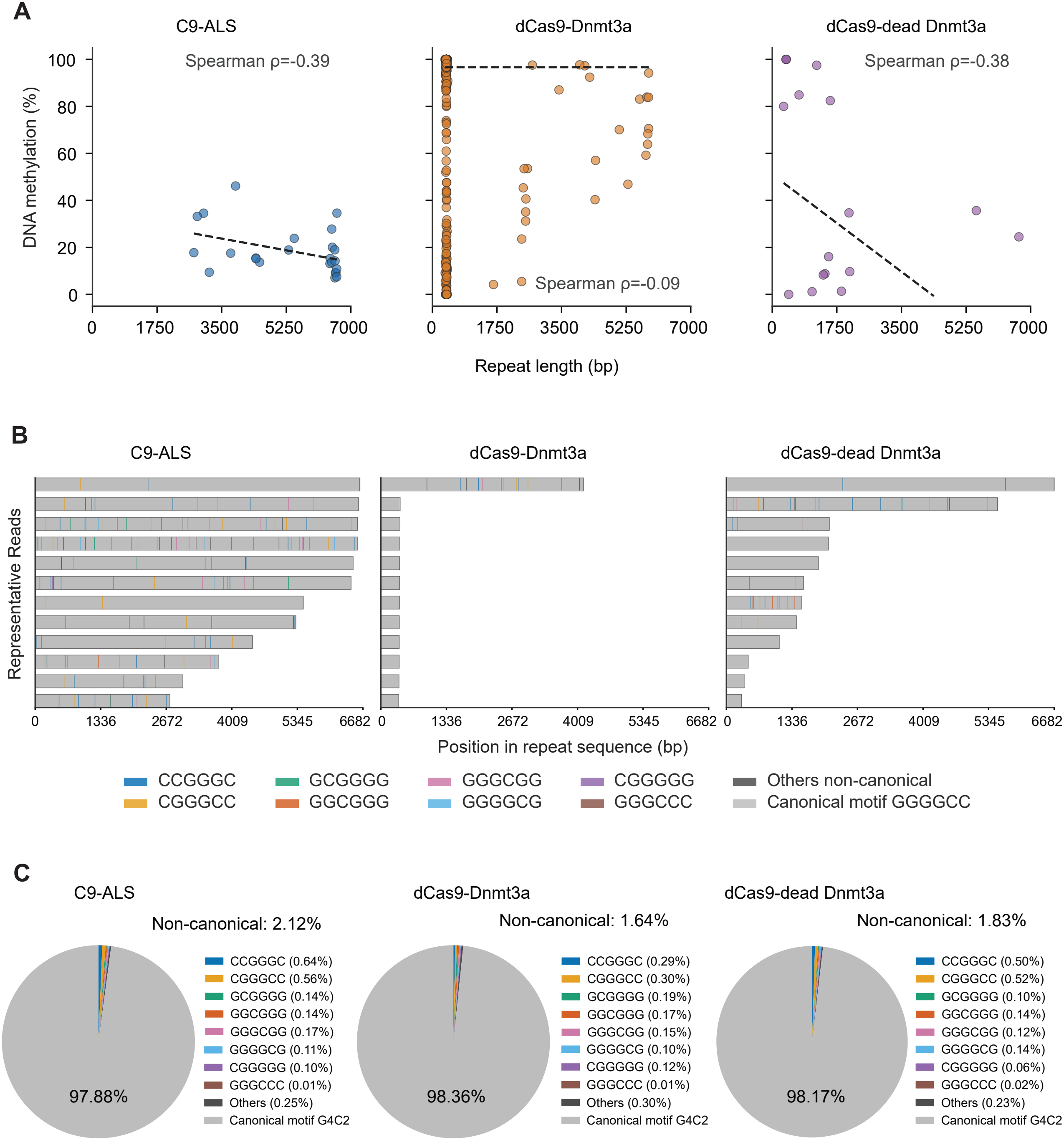
Mutation, interruption, methylation, and length of G4C2 repeats after editing. A. Relationship between repeat length and DNA methylation of the mutant *C9orf72* allele in mock C9-ALS iPSCs, or edited by dCas9-Dnmt3a with G4C2 target sgRNA, or edited by dCas9-dead Dnmt3a with G4C2 target sgRNA. Each point represents one read. Dashed lines indicate Theil–Sen robust regression trends, and ρ denotes Spearman’s rank correlation coefficient. B. G4C2 repeat sequence composition of 12 representative mutant-allele reads from each group in A, displayed from longest to shortest. Reads were sampled across 12 equal-frequency repeat-length strata, with one read selected from each stratum based on proximity to the median repeat length. Bar length represents the repeat length. Light gray denotes the canonical G4C2 unit (GGGGCC); colors identify the indicated 8 noncanonical six-base motifs including CCGGGC, GCGGGG, GGGCGG, CGGGGG, CGGGCC, GGCGGG, GGGGCG, and GGGCCC. C. G4C2 repeat sequence composition across all mutant-allele reads from each group in A. Percentages above the pie charts indicate the total fraction of noncanonical repeat motifs, while percentages within the charts indicate the fraction of canonical GGGGCC motifs. The accompanying legends show the percentages of individual noncanonical motifs.

**Supplementary Figure S4.**
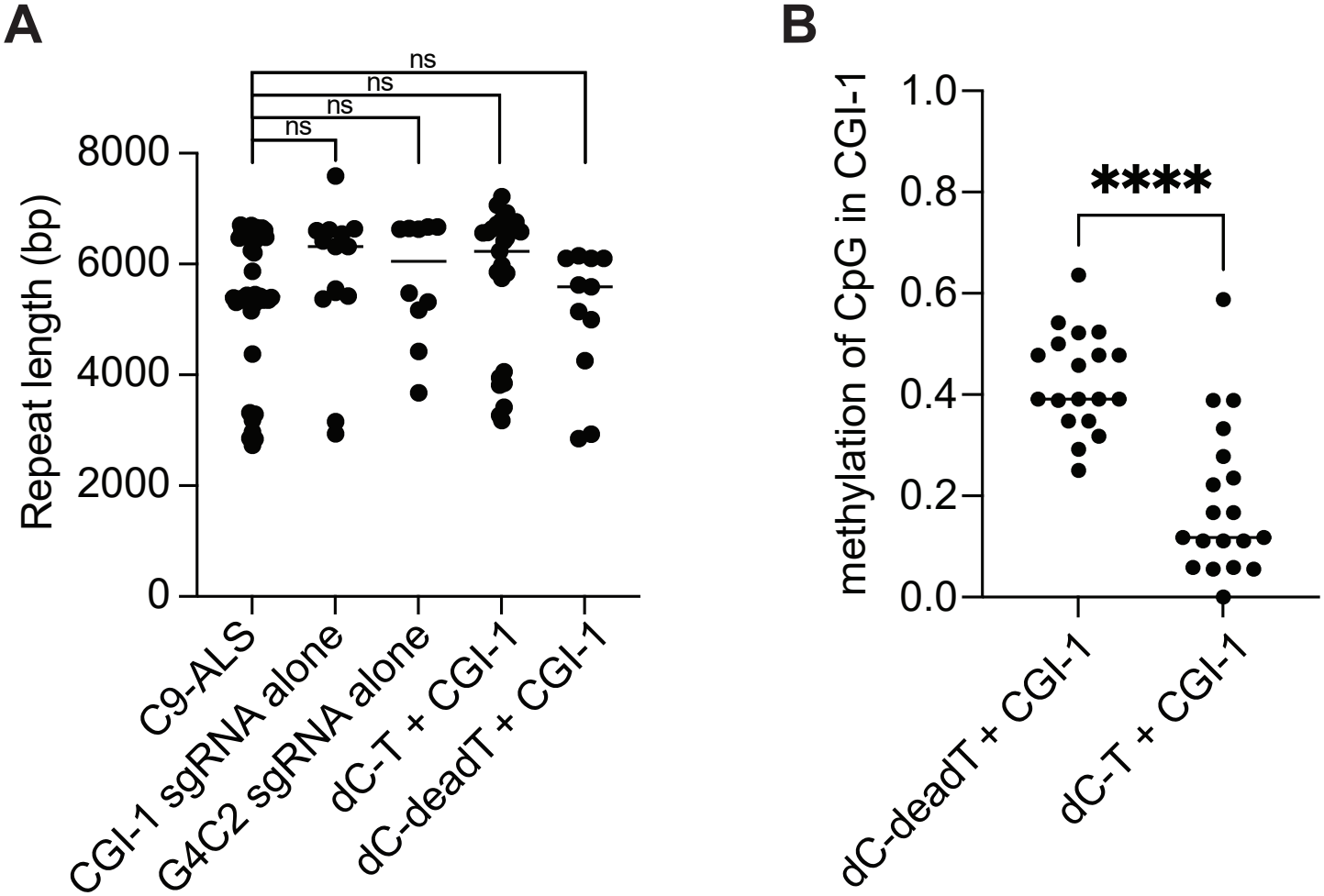
The effect on G4C2 repeats by target sgRNAs only or dCas9-Tet1 or dCas9-dead Tet1 with CGI-1 target sgRNA. A. Long-read sequencing analysis of G4C2 repeat length (bp) in unedited C9-ALS iPSC, or edited by CGI-1 target sgRNA only, G4C2 target sgRNA only, dCas9-Tet1 (dC-T) or dCas9 fused with catalytically dead Tet1 (dC-dT) with CGI-1 target sgRNA. (N= 10-53 reads per group, each dot represents an individual full-length read; horizontal lines represent the mean. n.s. not significant by Kruskal-Wallis test with Dunn’s post-hoc analysis). B. Demethylation of CGI-1 in C9-ALS iPSCs edited with dC-dT or dC-T, with CGI-1 targeting sgRNA. Each point represents one CpG site within CGI-1; line represents the mean value of methylation level. (N=2, ****P<0.0001, Mann-Whitney U test).

**Supplementary Figure S5.**
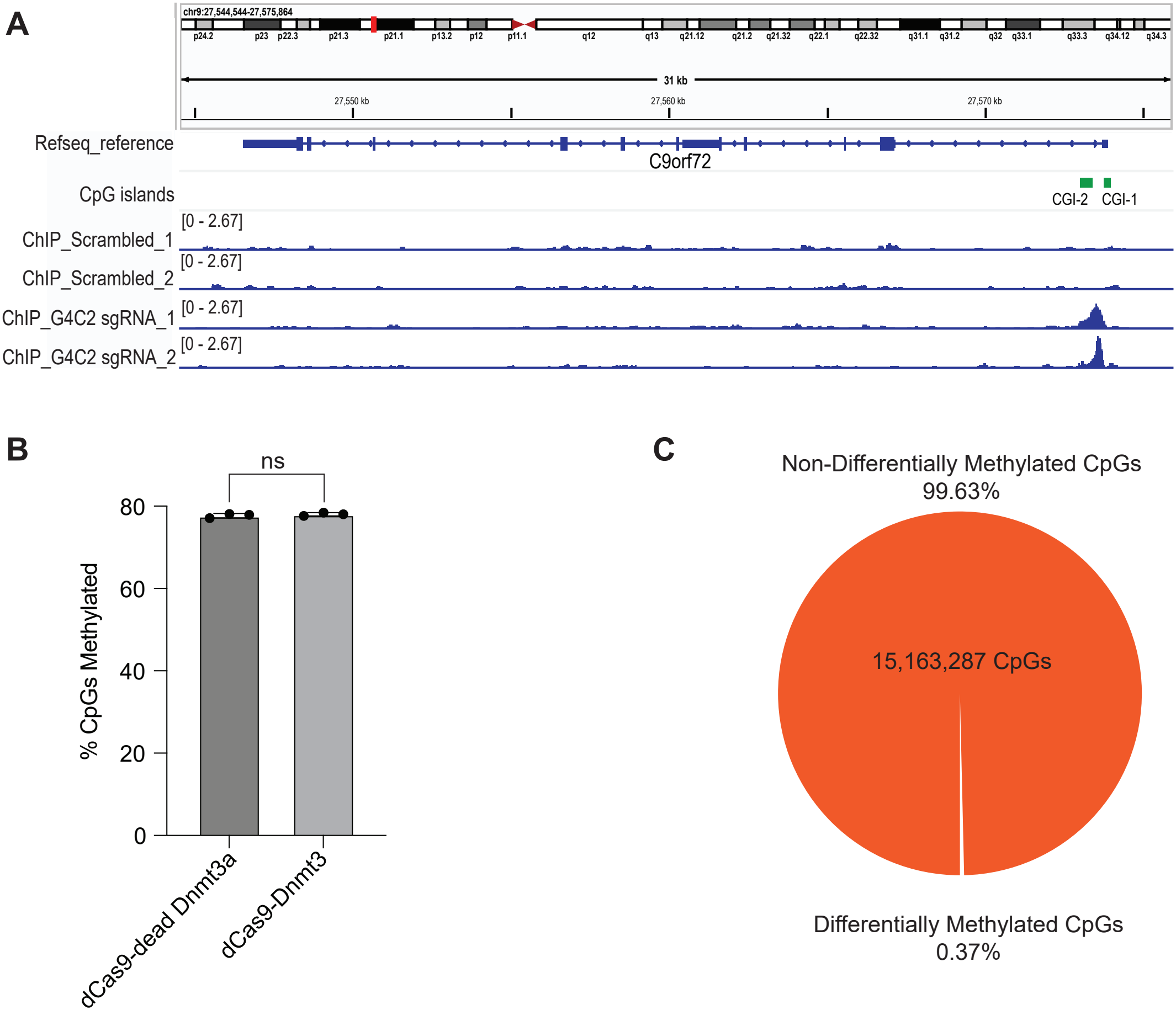
ChIP-seq track and WGBS of C9-ALS iPSC edited by dCas9-Dnmt3a or dCas9-dead Dnmt3a. A. ChIP-seq using anti-Cas9 antibody showing the enrichment of editor at the G4C2 repeats region of C9orf72 locus by G4C2 target sgRNA, but not by scrambled control sgRNA. B. Average of CpG methylation levels in C9-ALS iPSC edited by dCas9-Dnmt3a or dCas9-dead Dnmt3a with G4C2 target sgRNA. N=3; shown is the mean percentage ± SD of biological replicates. ns (not significant), Student’s *t*-test. C. Total CpG number and percentages of CpG showing differential methylation between two groups.

**Supplementary Figure S6.**
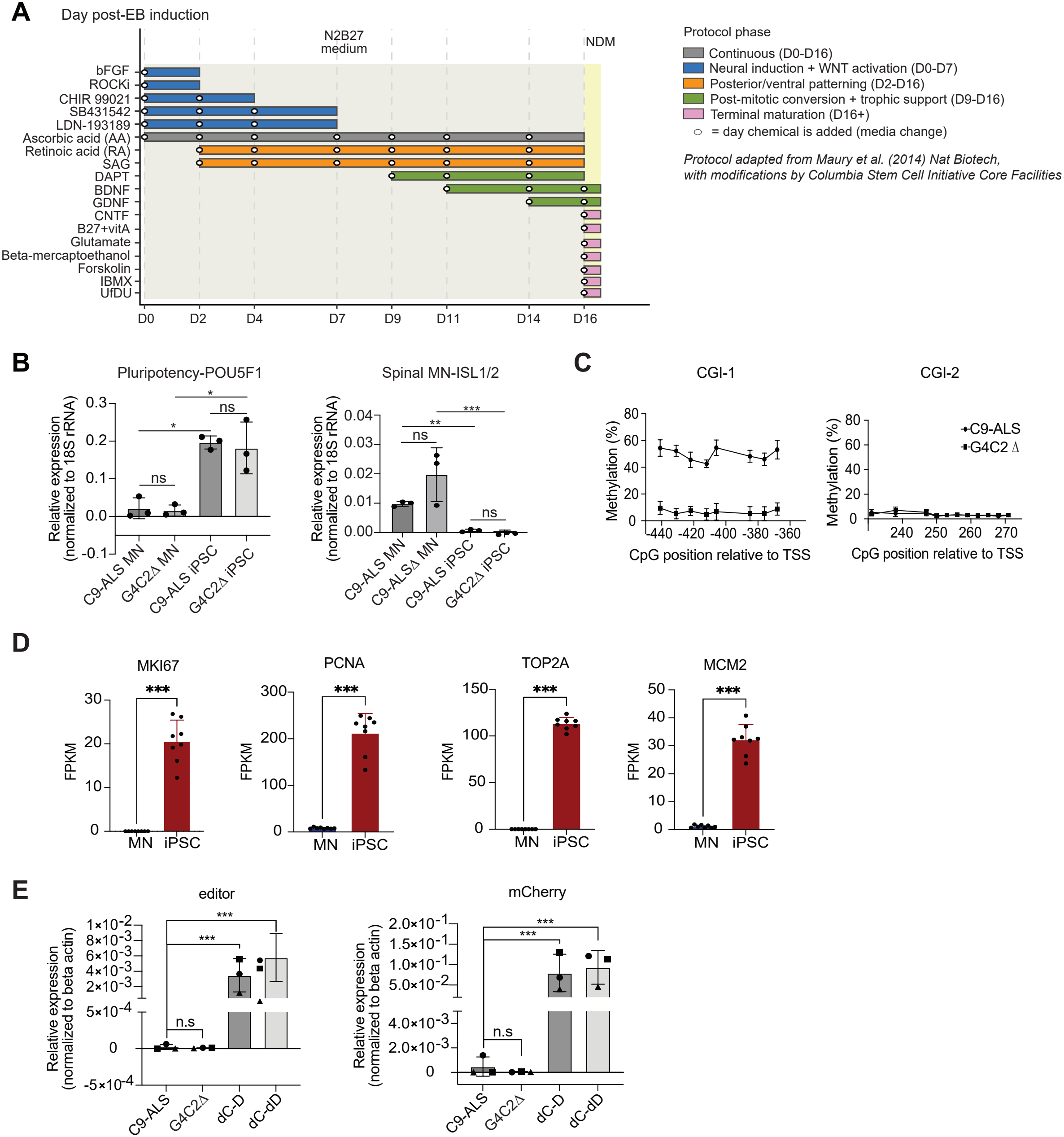
C9-ALS Motor neuron differentiation and characterization. A. Scheme showing small-molecule addition timeline for differentiating C9-ALS iPSC to motor neurons. Embryoid bodies (EBs) were induced from C9-ALS iPSCs and patterned through sequential medium changes (open circles) every 2-4 days. Bars are color-coded by protocol phase: neural induction with dual SMAD inhibition and WNT activation (blue; bFGF, ROCKi, SB431542, LDN-193189, CHIR 99021), posterior/ventral patterning (orange; retinoic acid, SAG), post-mitotic conversion and trophic support (green; DAPT, BDNF, GDNF) and terminal maturation in supplemented NDM (pink). Ascorbic acid is present throughout the protocol. Each bar also indicates the period a chemical is present in the medium. B. qPCR analysis of the pluripotency factor *POU5F1* and spinal motor neuron marks *ISL1/2* using C9-ALS iPSC and motor neurons (N=3; shown is the mean relative expression set to housekeeping gene 18S rRNA ± SD of biological replicates. *P < 0.05, **P<0.01, ***P<0.001, One-way ANOVA with Tukey’s post-hoc analysis) C. Pyrosequencing showing methylation levels of CGI-1 and CGI-2 in C9-ALS motor neurons or isogenic control (n=3, shown is the mean of methylation level ± SD of biological replicates) D. RNA-sequencing FPKM values for classical cell proliferation and cell-cycle markers (*MKI67, PCNA, TOP2A, MCM2*) in MNs were compared with the iPSCs they were derived from. All four markers were significantly reduced upon differentiation (n=8, shown is the mean of expression level ± SD of biological replicates, ***P=0.0002, Mann-Whitney U test) E. qPCR analysis of editor expression and mCherry expression for sgRNA in unedited C9-ALS MN, edited by dC-D or dC-dD, with a G4C2 target sgRNA. MNs were treated with doxycycline (1 ug/mL) to induce editor expression. (N=3; shown is the mean relative expression set to housekeeping gene ± SD of biological replicates. ***P<0.001, One-way ANOVA with Dunnett’s post-hoc analysis).

**Supplementary Figure S7.**
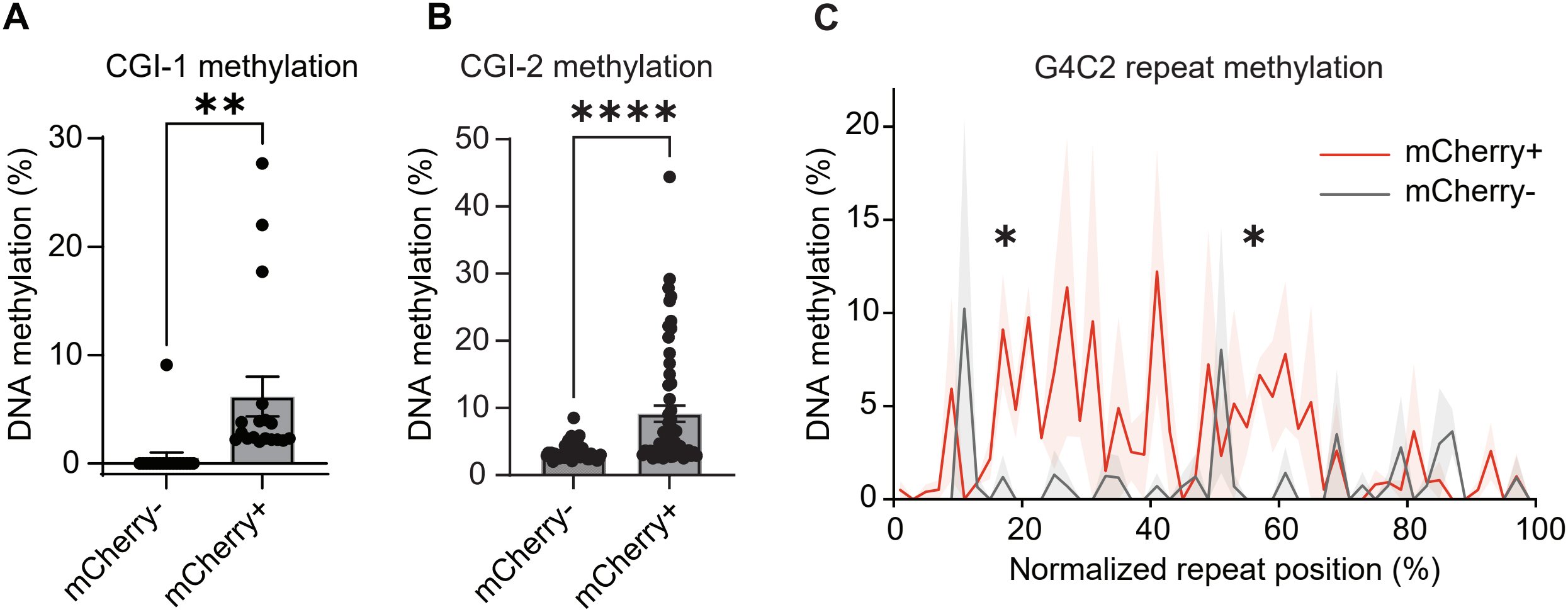
Methylation levels of CGI1, CGI2, and G4C2 repeats in edited C9 mice. A. Quantification of the methylation level of CpG sites within the CGI-1 region of *C9orf72* locus using mCherry+ and mCherry- nuclei isolated from C9 mice carrying a LSL-dCas9-Dnmt3a transgene transduced by AAV9 expressing the CGI-1 target sgRNA with mCherry-KASH mark. (N=3; shown is the mean percentage ± SD of biological replicates, ** P < 0.01, two-tailed paired t test) B. Quantification of the methylation level of CpG sites within the CGI-2 region of *C9orf72* locus using mCherry+ and mCherry- nuclei isolated from C9 mice carrying a LSL-dCas9-Dnmt3a transgene transduced by AAV9 expressing the CGI-2 target sgRNA with mCherry-KASH mark. (N=3; shown is the mean percentage ± SD of biological replicates, **** P < 0.0001, two-tailed paired t test) C. Binned quantification of the methylation level of CpG sites within the G4C2 repeats of *C9orf72* locus using mCherry+ and mCherry- nuclei isolated from C9 mice carrying a LSL-dCas9-Dnmt3a transgene transduced by AAV9 expressing the G4C2 target sgRNA with mCherry-KASH mark. (N=3; Lines show the mean of methylation level and shades show the ± SD of biological replicates, * P < 0.05, two-tailed paired t test within each bin with Holm correction)

